# A laminar spatially heterogeneous whole-brain model captures resting-state EEG and fMRI

**DOI:** 10.64898/2026.12.13.773649

**Authors:** Stanislav Jiricek, Vincent S.C. Chien, Helmut Schmidt, Vlastimil Koudelka, Radek Marecek, Stella M. Sánchez, Dante Mantini, Jaroslav Hlinka

## Abstract

While simultaneous electroencephalography (EEG) and functional MRI (fMRI) are routinely recorded and the empirical link between their signals is extensively studied, how both signals arise from the same underlying dynamics remains poorly understood. Here, we present a laminar, spatially heterogeneous whole-brain model that generates both EEG and blood-oxygen-level-dependent (BOLD) signals endogenously from its neuronal population activity. Each of the 41 cortical areas is modeled as an eight-population laminar microcircuit, coupled via empirical structural connectivity, with cortical hierarchy derived from the T1-weighted/T2-weighted (T1w/T2w) ratio modulating local properties, thalamic input and feedforward/feedback projections. Using a genetic algorithm, we jointly optimized 27 parameters to match group-averaged features from 72 simultaneous EEG-fMRI recordings, namely BOLD functional connectivity (*R*_BOLD_ = 0.63), posterior EEG power spectra (*R*_EEG_ = 0.92), and spatial relative alpha power distribution (*R*_RelAlpha_ = 0.72). Sensitivity and knockout analyses identified inhibitory interneuronal connectivity and cortical heterogeneity as necessary components for the fitted model to reproduce multimodal EEG-fMRI features, with the T1w/T2w spatial pattern required specifically for the local scaling of the somatostatin and parvalbumin populations, where the model rarely remained stable under surrogate maps. At the optimized parameters, the anticorrelation between occipital alpha power and the BOLD signal was significantly weaker than in the empirical data. The sensitivity analysis identified two parameters that each produced an anticorrelation as strong as observed empirically when varied individually, the hierarchy scaling of the parvalbumin population and the superficial/deep ratio of feedforward input, though only away from their fitted values. The three group-averaged targets therefore do not constrain the model towards the empirical alpha-BOLD anticorrelation.

**Author summary:** Electroencephalography (EEG) follows electrical rhythms millisecond by millisecond, while functional magnetic resonance imaging (fMRI) tracks blood oxygenation over seconds. Both are thought to arise from the same activity, but how remains unclear. We built a model of 41 cortical areas that produces both signals from the same simulated activity. Each area has excitatory and inhibitory cells in superficial and deep layers, areas are linked by fiber pathways estimated from diffusion MRI, and local properties vary along the cortical hierarchy. One parameter set reproduced three features: fMRI functional connectivity, the shape of the EEG spectrum, and the map of alpha power. The hierarchy mattered most where it scales the density of two inhibitory cell types. Replacing it with random patterns of the same smoothness left the model mostly unable to settle into stable activity. A well-known link between EEG and fMRI is that strong alpha activity comes with a low fMRI signal in the same regions. In the model this coupling was not significant at the fitted values and appeared only when one of two parameters moved away from them, suggesting that matching functional connectivity and EEG spectral features is not enough to pin down how the two signals are coupled.

## Introduction

To date, while some partial empirical relationships between concurrently measured resting-state electroencephalography (EEG) and functional magnetic resonance imaging (fMRI) blood-oxygen-level-dependent (BOLD) signals have been identified (Jiricek et al., 2025), no comprehensive picture or mechanistic explanation of their coupling has been established. These modalities, even though recorded simultaneously, are often analyzed separately, leading to parallel theories of brain function based on fast but spatially less precise EEG and slow but spatially precise BOLD (Abreu et al., 2018). Without a unified theoretical framework, it remains unclear whether EEG and fMRI reflect the same underlying neural phenomena.

Numerous data-driven studies have examined relationships between EEG and fMRI by correlating oscillatory power in specific frequency bands with BOLD spatiotemporal features (Abreu et al., 2018). Only one pattern emerges reliably across studies: an anticorrelation between parieto-occipital alpha power (8-12 Hz) and BOLD fluctuations in sensory areas (Goldman et al., 2002; Laufs et al., 2003; Mantini et al., 2007; Jiricek et al., 2025). However, this pattern shows high inter-subject variability (Gonçalves et al., 2006) and weak correlations (|*r*| *<* 0.3) (Mantini et al., 2007), making single-subject inference extremely challenging. A mechanistic framework capable of generating both signals from shared neural principles would provide a natural path forward, with group-level modeling as a necessary first step toward understanding the sources of this inter-subject variability.

Whole-brain network modeling represents one such framework, generating both modalities typically from simple local neural mass models interconnected via structural connectivity (SC), a proxy for white matter connectivity (Deco et al., 2009, 2013). Several recent studies have applied this framework to explain the EEG alpha-BOLD relationship (Schirner et al., 2018; Pang and Robinson, 2018; Mercadal et al., 2025). Schirner et al. (2018) pioneered a hybrid approach by directly fitting BOLD time series while injecting empirical EEG into a dynamic mean field model (Wong and Wang, 2006). However, this approach relies on empirical EEG as an external input rather than generating oscillations endogenously, which precludes investigation of the mechanisms underlying EEG generation itself. Pang and Robinson (2018) approximated BOLD using low-frequency EEG components in a cortico-thalamic model, reporting anticorrelation not time-resolved within recordings but rather as a between-recordings comparison (where recordings with lower alpha power showed higher low-frequency spectral component). Most recently, Mercadal et al. (2025) obtained the alpha-BOLD anticorrelation in a laminar neural mass model, where it arises within a single column from the coupling between alpha and gamma activity, and used layer-specific targeting of inter-areal connections to set the sign of BOLD correlations between areas. However, the spatial distribution of the alpha-BOLD relationship across the cortex, namely which regions show anticorrelation and which show positive coupling, was not systematically examined. Moreover, all cortical areas shared identical local dynamics, with regional variation arising solely from fitted connectivity signs rather than from the well-documented differences in local cortical properties across the hierarchy (Burt et al., 2018).

None of the studies above jointly integrates laminar organization, interneuron diversity and hierarchical heterogeneity. Modern whole-brain models increasingly incorporate regional heterogeneity rather than assuming global homogeneity (Demirtaş et al., 2019; Sanz Perl et al., 2023; Deco et al., 2026), as region-specific properties improve simulation fidelity. Laminar recordings also reveal distinct oscillatory activity in superficial and deep layers (Bastos et al., 2018; Sanchez-Todo et al., 2023; Halgren et al., 2019); inter-areal feedforward and feedback connections are thought to terminate differently in their target area, feedforward projections mainly in superficial layers and feedback projections in both superficial and deep layers (Markov et al., 2014; Mejias et al., 2016). Cortical interneuron diversity, particularly parvalbumin (PV), somatostatin (SST), and vasoactive intestinal peptide (VIP) populations, is fundamental to circuit computation (Tremblay et al., 2016; Jiang et al., 2015), with distinct connectivity patterns and time constants shaping oscillations (Hahn et al., 2022). Previous work using a multilayer local model with distinct neuron types demonstrated that the sign of the alpha-BOLD correlation depends on the specific configuration of inputs to the area (Chien et al., 2025). The MRI-derived T1-weighted/T2-weighted (T1w/T2w) ratio indexes the cortical hierarchy gradient, capturing the main direction of variation in local microcircuit properties and inter-areal connectivity profiles (Burt et al., 2018). As T1w/T2w modulates both local and inter-areal input properties across areas, a whole-brain model driven by T1w/T2w is a good candidate to reproduce the spatial alpha-BOLD pattern. The spatial pattern of EEG alpha-BOLD coupling also correlates with cell-type and receptor gradients (Jiricek et al., 2026), further motivating a model in which laminar organization, interneuron diversity and hierarchical heterogeneity generate the two modalities from shared dynamics.

Here, we developed a laminar, spatially heterogeneous whole-brain model incorporating the aforementioned principles and endogenously generating both EEG and BOLD signals to test the empirically observed alpha-BOLD correlation pattern. Each cortical area comprises eight neural populations (PYR, PV, SST, and VIP neurons in both superficial and deep layers) with empirically derived connectivity (Jiang et al., 2015) and Wilson-Cowan dynamics investigated in previous studies (Hahn et al., 2022; Wilson and Cowan, 1972). Brain areas are anatomically connected via SC (Škoch et al., 2022), incorporating conduction delays (Deco et al., 2009). Inter-areal feedforward/feedback connections are modulated by T1w/T2w-based cortical hierarchy (Burt et al., 2018; Demirtaş et al., 2019). We optimized 27 model parameters using a genetic algorithm to simultaneously match empirical BOLD functional connectivity, posterior EEG power spectra, and spatial EEG alpha power distribution from group-averaged data of 72 subjects’ EEG-fMRI recordings. We then tested whether the model replicates the alpha-BOLD correlation pattern. Using sensitivity and knockout analyses, together with spatial null modeling, we identified which biological features are essential for simulating realistic multimodal brain dynamics.

## Results

### Whole-brain model architecture

We developed a whole-brain computational model (Figure 1) that generates both EEG and fMRI BOLD signals from shared neural dynamics. We fit the model to empirical EEG and BOLD features and then examined the alpha-BOLD correlation pattern, a feature not included in the optimization, both at the fitted parameters and across the parameter space. The model architecture rests on three principles. These are (1) cortical microcircuit organization with distinct excitatory and inhibitory populations across cortical layers, (2) large-scale SC between cortical areas, and (3) cortical hierarchy shaping local microcircuit properties and inter-areal connectivity.

**Figure 1.**
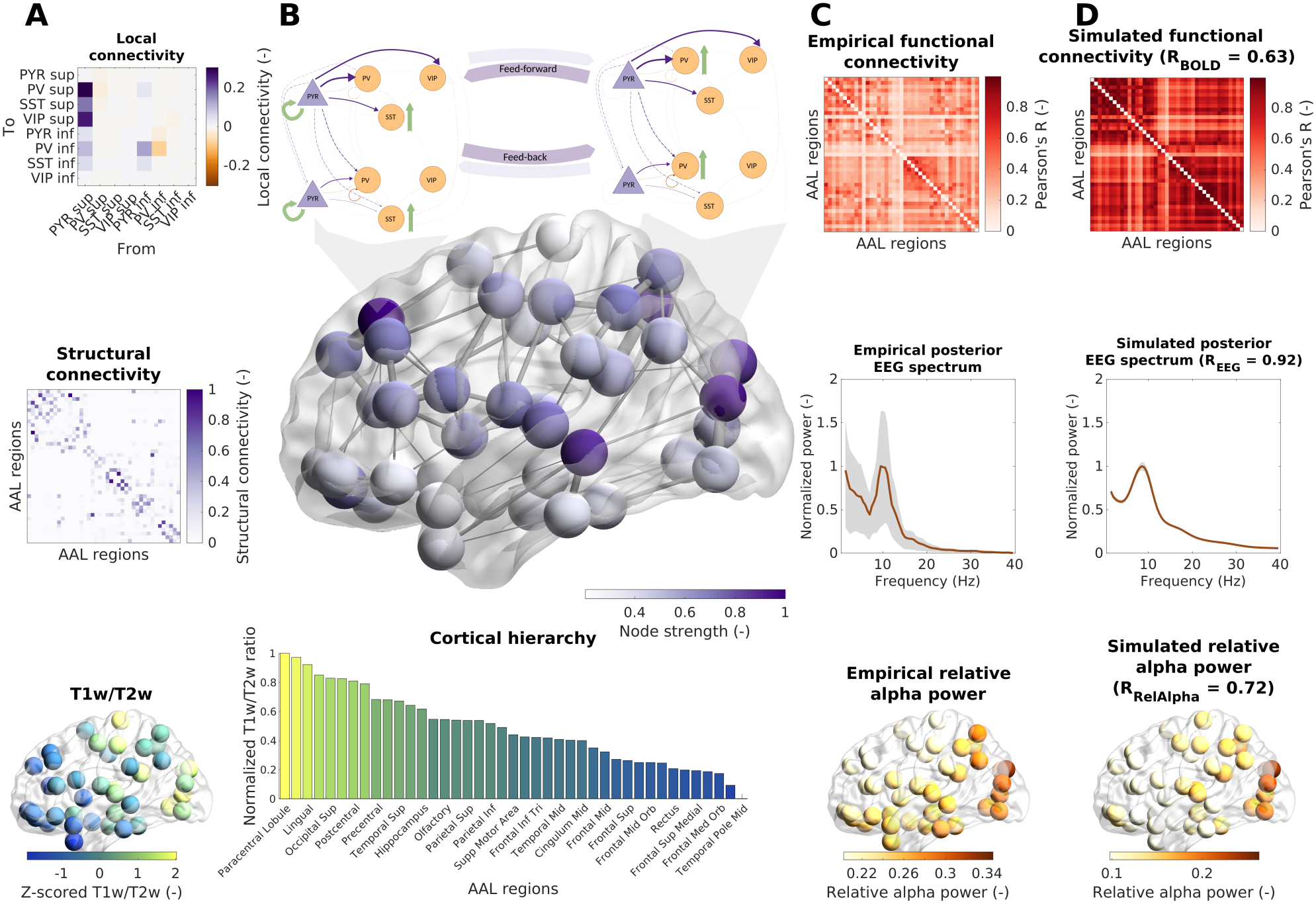
Whole-brain model architecture, optimization targets and obtained fit. (**A**) Structural empirical data. Top: local microcircuit connectivity matrix between eight neuronal populations (PYR, PV, SST, VIP in superficial and deep layers) from Hahn et al. (2022). Middle: SC matrix of 41 cortical areas (left hemisphere, AAL atlas) from Škoch et al. (2022). Bottom: T1w/T2w values defining cortical hierarchy from Burt et al. (2018). (**B**) Model structure. Top: the whole-brain model with visualized connection strengths (color-coded node strength). Bottom: hierarchy ranking of left hemisphere cortical areas based on T1w/T2w ratio. (**C**) Optimization targets. Top: BOLD functional connectivity. Middle: posterior EEG power spectrum. Bottom: spatial distribution of relative alpha power. (**D**) Obtained fit. Top: simulated BOLD functional connectivity (*R*_BOLD_ = 0.63). Middle: simulated posterior EEG power spectrum, mean across 200 simulation runs with the 5th-95th percentile range shaded (*R*_EEG_ = 0.92). Bottom: simulated spatial distribution of relative alpha power (*R*_RelAlpha_ = 0.72). All functional data features are based on the EEG-fMRI dataset from Jiricek et al. (2025).

At the local level, each of the 41 cortical areas (left hemisphere, AAL atlas) is modeled as a neural mass comprising eight neuronal populations: pyramidal neurons (PYR), parvalbumin-expressing interneurons (PV), somatostatin-expressing interneurons (SST), and vasoactive intestinal peptide-expressing interneurons (VIP), each represented in both superficial and deep cortical layers. The connectivity between these populations follows empirically derived microcircuit architecture (Jiang et al., 2015; Hahn et al., 2022) (Figure 1A, top). At the global level, inter-areal connections are defined by SC (Figure 1A, middle) derived from diffusion-weighted imaging (DWI) (Škoch et al., 2022), incorporating axonal conduction delays based on white matter tract lengths.

The model incorporates cortical heterogeneity at two levels, local microcircuit coupling and inter-areal connectivity, both governed by a single MRI-derived T1w/T2w gradient (Burt et al., 2018; Demirtaş et al., 2019), a proxy for cortical myelination (Figure 1A-B, bottom). Feedforward (FF) and feedback (FB) connections carry cell-type-specific weights, inspired by the laminar anatomy of cortical projections (Markov et al., 2014; Mejias et al., 2016).

We optimized the model using a genetic algorithm to simultaneously fit three group-averaged empirical targets derived from a large concurrent EEG-fMRI dataset (72 subjects): (1) BOLD functional connectivity across all cortical area pairs, (2) average source-localized EEG power spectrum from the five posterior areas with the highest relative alpha power, and (3) spatial distribution of relative alpha power (8-12 Hz) across all cortical areas (Figure 1C). The optimization simultaneously explored 27 free parameters, including time constants for each cell type, local and inter-area connectivity coupling strengths, T1w/T2w-based hierarchical scaling factors, FF/FB target weights, noise amplitude, and conduction delay scaling (see Methods for detailed descriptions).

### Optimized model captures multimodal brain dynamics

The optimized model reproduced all three target features (Figure 1D). Simulated BOLD functional connectivity (Figure 1D, top) correlated with the empirical matrix (*R*_BOLD_ = 0.63), reproducing the overall correlation structure with a shift to higher correlation values, which was not controlled for in the cost function. The model reproduced the characteristic 1/f spectral shape of EEG power with a prominent alpha peak at 9 Hz (Figure 1D, middle; *R*_EEG_ = 0.92) for posterior brain regions. The spatial distribution of relative alpha power across cortical areas (Figure 1D, bottom) matched empirical observations (*R*_RelAlpha_ = 0.72), with the highest alpha power in parieto-occipital regions and a systematic decrease towards frontal regions. The optimized parameter set is the best of 20 runs of the genetic algorithm and one of several parameter sets with a similar fit (see Limitations). All further analyses start from it.

### Sensitivity of the three fits to each parameter

To systematically identify which model components are essential for reproducing multimodal brain features, we performed a one-at-a-time sensitivity analysis (Figure 2). For each parameter and each of the three optimization targets, the variance of the fit across the 29 settings of that parameter above its lower bound was divided by the sum of these variances over all 27 parameters, giving a relative sensitivity that sums to one across parameters.

**Figure 2.**
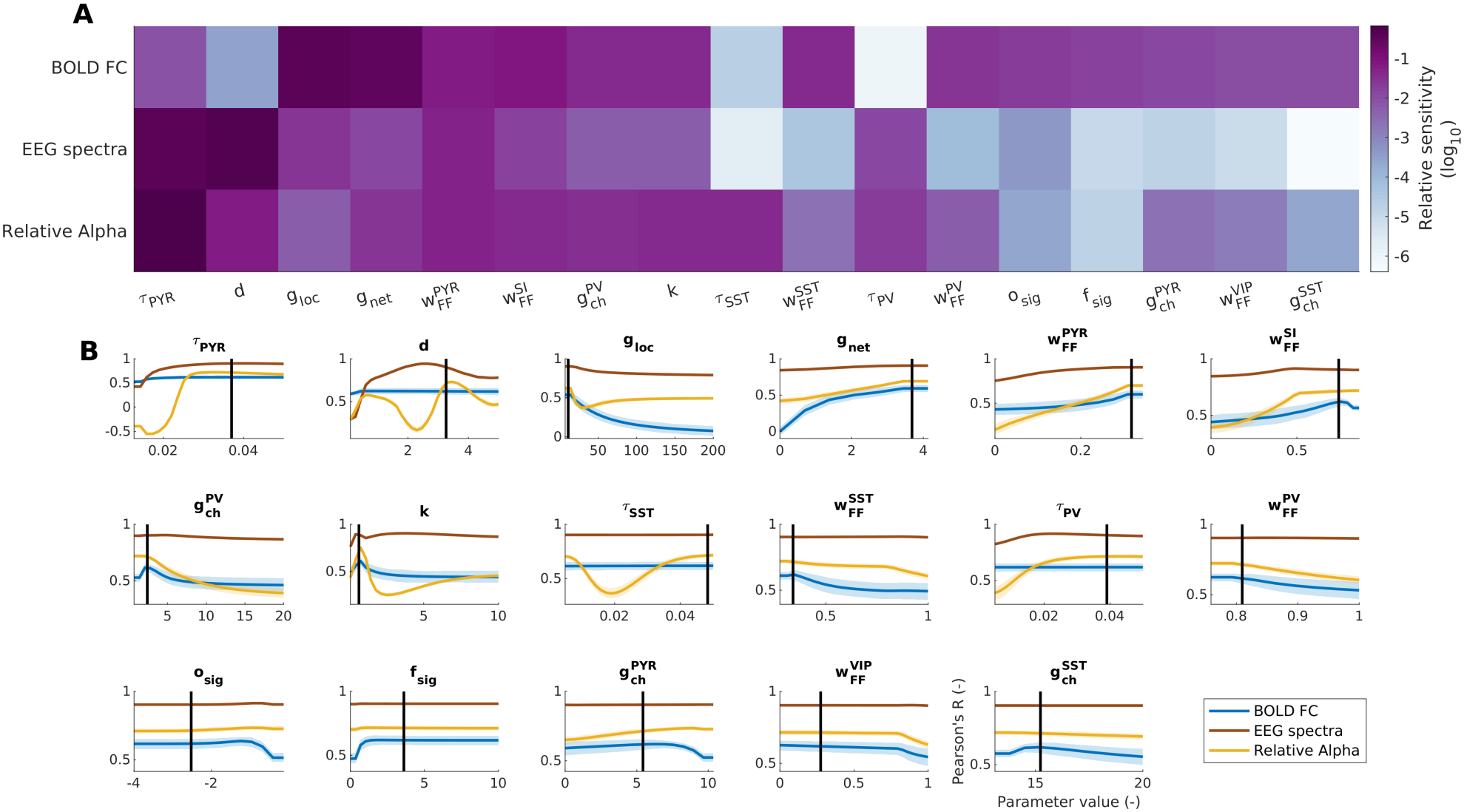
Sensitivity analysis of model parameters. (**A**) One-at-a-time relative sensitivity analysis (log scale) for the 17 parameters with sensitivity greater than 0.01 for at least one target feature, showing their contributions to BOLD functional connectivity, EEG power spectra, and relative alpha power spatial distribution. (**B**) Sensitivity curves for the same 17 parameters, illustrating variation in each optimization target across parameter ranges. Optimized parameter values are indicated by vertical black lines.

Of the 27 free parameters (see Supplementary Table S1 for a full list with descriptions), 17 showed a relative sensitivity greater than 0.01 for at least one target feature, indicating at least some influence on the optimization targets (Figure 2A). The most influential parameters overall were the time constant of PYR neurons (*τ*_PYR_) and the delay matrix scaling (*d*), which primarily shaped EEG spectra and relative alpha power distributions. Local connectivity scaling (*g*_loc_) and global SC scaling (*g*_net_) followed, with BOLD functional connectivity being most influenced by these parameters. Hierarchy-related parameters closely followed, with FF connection weights to PYR neurons and the superficial/deep layer ratio of FF connections having influence across all three modalities. The spatial distribution of relative alpha power was dominated by *τ*_PYR_, with smaller contributions of *d*, 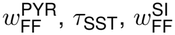 and *k*, and still smaller ones of 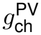, *g*_net_ and *τ*_PV_.

The sensitivity curves (Figure 2B) showed nonlinear relationships between parameters and individual optimization targets. For example, the PYR neurons’ time constant showed a relative alpha power curve that transitioned from negative to positive values before plateauing, while the delay matrix scaling exhibited a wave-like sensitivity pattern. The delay matrix scaling showed distinct optimal values for EEG spectra and relative alpha power; the fitted value thus represents a compromise between the two targets. In contrast, several parameters (local connectivity scaling, global network scaling, FF connection weights to PYR, SST, and PV populations, local hierarchy scaling for PV, and the slope of the input-output transfer function) exhibited clear maxima at similar parameter values, indicating consistent optimal ranges across all three targets.

### Parameter effects per frequency, connection and area

To examine parameter effects on each optimization target in detail, we analyzed their influence across the EEG frequency spectrum, BOLD functional connectivity matrix, and spatial distribution of relative alpha power (Figure 3).

**Figure 3.**
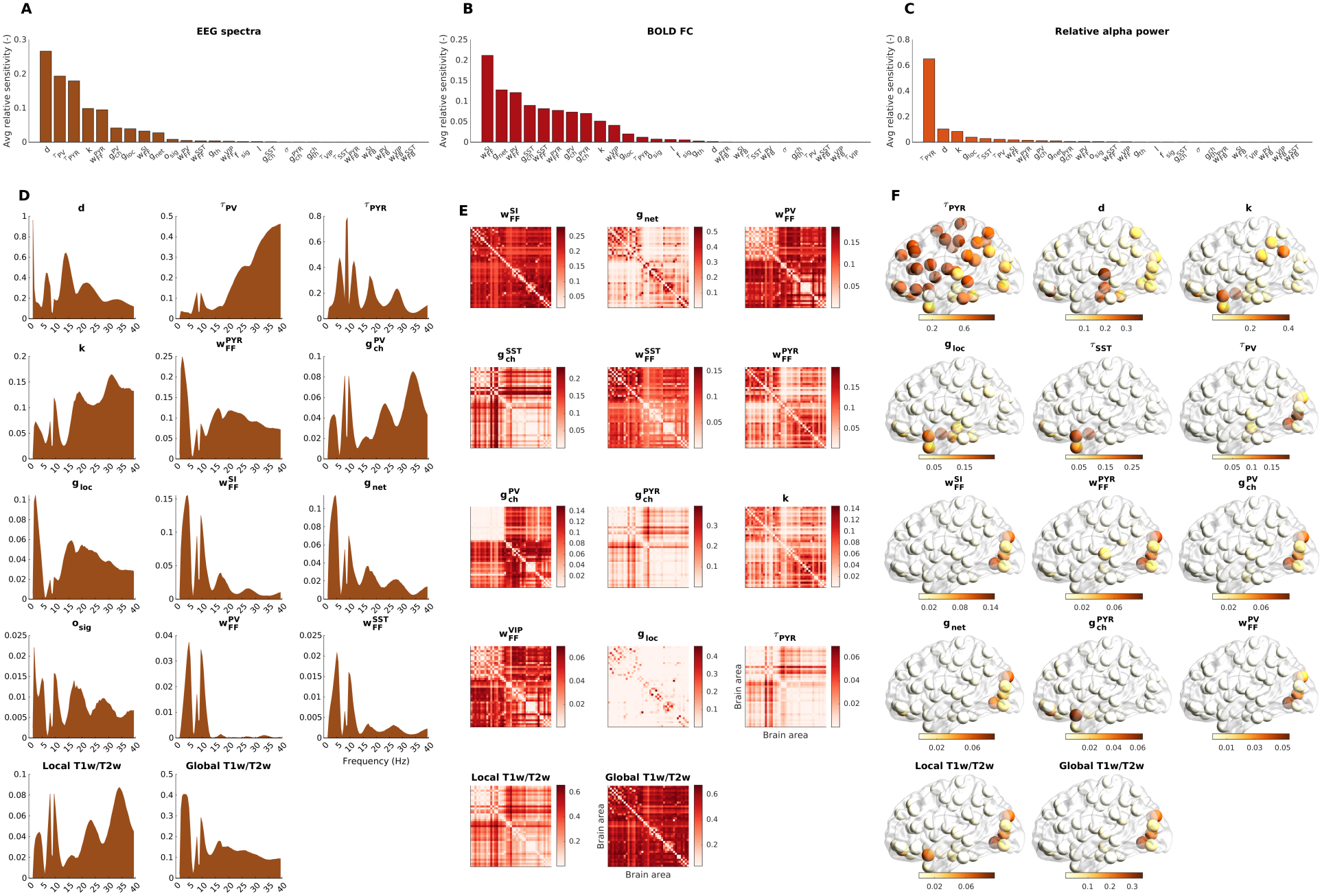
Detailed sensitivity analysis across optimized features. (**A**) Relative sensitivity of all 27 model parameters for the EEG power spectrum. (**B**) Relative sensitivity for BOLD functional connectivity. (**C**) Relative sensitivity for the spatial distribution of relative alpha power. Panels (**D**)-(**F**) show the parameters with a relative sensitivity above 0.01. (**D**) Relative sensitivity of the EEG power spectral density at each frequency. (**E**) Relative sensitivity of each BOLD functional connection. (**F**) Relative sensitivity of the relative alpha power of each cortical area, with color intensity representing the relative sensitivity.

For EEG power spectra (Figure 3A,D), parameters exhibited frequency-specific effects including amplitude modulation and frequency shift of the alpha peak as well as aperiodic component slope and offset modulation (see Supplementary Figure S1). The delay scaling (*d*) was the most sensitive parameter for posterior EEG spectral shape. Decreasing delays shifted EEG spectral power towards low-frequency activity (<2 Hz), likely by disrupting the resonance conditions sustaining the alpha peak. PV interneuron time constant (*τ*_PV_) was the second most sensitive parameter, acting mainly above 20 Hz and on the alpha peak, which shrank with decreasing *τ*_PV_. PYR population time constant (*τ*_PYR_) showed strong modulation of alpha peak amplitude and shift towards higher frequencies with decreasing time constant, with a qualitative transition to a high-amplitude 9 Hz peak for very low time constants (<10 ms). The slope of the input/output transfer function (*k*) strongly modulated the spectral shape and the alpha peak amplitude and frequency, and at lower parameter values a secondary peak appeared around 18 Hz. Decreasing FF connection strength to PYR populations 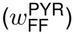 shifted power to lower frequencies and diminished the alpha peak, so the alpha peak in the model depends on this input. The FF target layer ratio 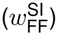, global SC scaling (*g*_net_), local hierarchical parametrization of the PV population 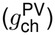, and local connectivity scaling (*g*_loc_) showed similar behavior, though with an opposite relationship. Among T1w/T2w-related parameters, local connectivity T1w/T2w scaling showed broad effects across the frequency spectrum, while global T1w/T2w scaling primarily influenced low frequencies (<4 Hz) but also had substantial effects on the rest of the spectrum.

For BOLD functional connectivity (Figure 3B,E), parameters altered specific connectivity patterns. *g*_net_ and *g*_loc_ primarily influenced connections that follow the SC pattern. 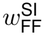 strongly influenced most connectivity pairs, with maximum changes observed in connections involving supramarginal, superior and inferior temporal, precentral, angular, and inferior parietal areas. All FF target weight parameters showed distinct effects on specific area connections. For example, 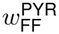 most strongly influenced precentral, supramarginal, superior temporal, postcentral, angular, and superior parietal areas. FF PV connection strength 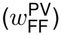 primarily affected connections with superior and middle temporal pole, lingual, paracentral lobule, hippocampus, calcarine, and cuneus. FF SST connection strength 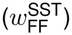 predominantly influenced connections in frontal regions including inferior orbital frontal, middle orbital frontal, superior medial frontal, anterior cingulum, and superior frontal areas. Finally, FF VIP connection strength 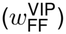 mainly affected connections involving superior and middle temporal pole, paracentral lobule, calcarine, cuneus, lingual, and middle cingulum. This interneuron-type and regional specificity suggests that distinct interneuron classes shape large-scale BOLD connectivity. Similarly, all local heterogeneity parameters showed effects on specific area connections. Local SST interneuron heterogeneity 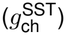 strongly influenced olfactory, rectus, and medial and superior orbital frontal areas. 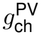 predominantly affected occipital regions including cuneus, superior and inferior occipital, calcarine, and lingual areas. The PYR self-excitation scaling, denoted 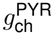, showed the most focal pattern, primarily influencing amygdala, olfactory, rectus, medial orbital frontal, and parahippocampal areas. Global T1w/T2w-related parameters showed broad influence across many connections, while summed local T1w/T2w-related parameters exhibited more specific patterns following the already mentioned areas.

The spatial distribution of relative alpha power sensitivities (Figure 3C,F) showed a dominant effect of *τ*_PYR_, which strongly influenced the whole brain, especially frontal and central regions where the relative influence of this parameter exceeded 0.8. The most affected areas were olfactory gyrus, rectus, medial and superior frontal gyri, as well as parahippocampal gyrus and hippocampus. Relative to *τ*_PYR_, all other parameters predominantly influenced parietal, occipital, and temporal regions including hippocampus. *d* strongly affected hippocampus, parahippocampal gyrus, and superior temporal gyrus. *k* strongly influenced amygdala, middle and superior temporal pole, angular gyrus, superior orbital frontal, inferior parietal, and supramarginal gyri. *g*_loc_ and SST interneuron time constant (*τ*_SST_) also influenced amygdala and superior and middle temporal pole. The remaining parameters (*τ*_PV_, 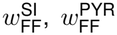 and 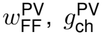 and 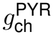, and *g*_net_) primarily influenced occipital regions including calcarine, lingual gyrus, cuneus, and superior occipital gyrus. Combined local and global T1w/T2w-related parameters predominantly affected these occipital regions.

### Fitting the three targets does not enforce a negative occipital alpha-BOLD coupling

We tested whether a model fitted to the three group-level targets also reproduces the anticorrelation between the alpha-band envelope and the BOLD signal, which was not part of the cost function. In the superior occipital gyrus, the area with the strongest anticorrelation in the empirical data (median *r*_emp_ = − 0.073 across 72 subjects, *p* = 0.0003, one-sided Wilcoxon signed-rank test), the median correlation across 200 simulations with the optimized parameters was *r*_sim_ = − 0.016, weaker than in the empirical data (two-sided Mann-Whitney U test, *p* = 0.033) and not significantly different from zero (one-sided Wilcoxon signed-rank test, *p* = 0.076). The spatial pattern of the coupling did not follow the empirical data either. The spatial map obtained by averaging the BOLD correlation maps for the alpha-band envelopes of the five posterior EEG regions with the highest relative alpha power was no more similar to the empirical map than surrogate maps with the same spatial autocorrelation structure (*r*_s_ = 0.02, *p* = 0.44, BrainSMASH surrogates).

As for the three optimization targets, we then evaluated the coupling of the superior occipital gyrus across the one-at-a-time sweep of all 27 parameters (Figure 4A). It was significantly negative (*q <* 0.05, Benjamini-Hochberg correction) at one or more settings of five parameters (all 27 parameters in Supplementary Figure S2). For *g*_loc_, *g*_net_ and 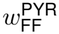 this was the case at only one or two settings, with a median coupling between − 0.059 and − 0.029, weaker than in the empirical data. For the other two parameters the coupling was negative over a wide range of values and reached the empirical value. These were an increase of the hierarchy scaling of PV output 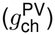, significant at all 19 settings from 7.59 to the upper bound of 20, and a decrease of the superficial/deep ratio of feedforward input 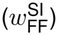, significant at 10 of the 12 settings from 0 to 0.379. Over these settings the median coupling ranged from −0.095 to −0.053 for 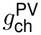 and from −0.080 to −0.037 for 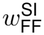, against −0.073 in the empirical data (Figure 4A). At the most anticorrelated settings, 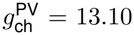 and 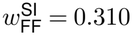 (Figure 4B), the coupling came at the cost of the other targets. *R*_BOLD_ fell from 0.63 to 0.49 and 0.52, *R*_EEG_ from 0.92 to 0.88 and 0.89, and *R*_RelAlpha_ from 0.72 to 0.44 and 0.54 (Figure 2B). A follow-up optimization that started from the optimized parameter set and added the superior occipital gyrus alpha-BOLD anticorrelation to the cost function did not find a joint optimum of the original three targets and the alpha-BOLD anticorrelation.

**Figure 4.**
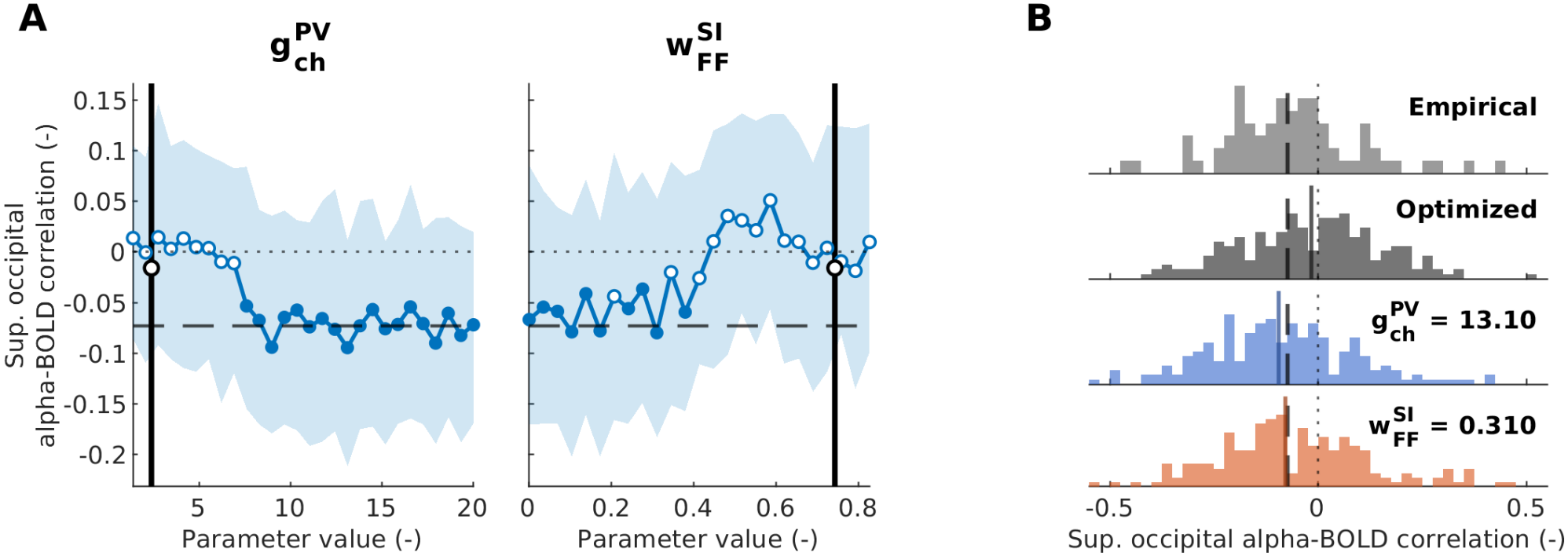
Alpha-BOLD coupling across the parameter space. (**A**) Correlation between the alpha-band envelope and the BOLD signal in the superior occipital gyrus as a function of the hierarchy scaling of PV output (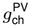, left) and of the superficial/deep ratio of feedforward input (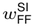, right). Points are the median across 200 simulation runs, filled where *q <* 0.05, and the shaded area is the interquartile range across runs. Vertical black lines mark the optimized values and the open black circles the median at the optimized parameters (note the optimization is with respect to the criterion including BOLD FC, EEG spectra, and EEG alpha power topography, but not the alpha-BOLD coupling explicitly), the dashed horizontal line the median across the 72 subjects in the empirical data (−0.073), the dotted line zero. (**B**) Distribution of the same correlation across the 72 subjects (empirical) and across 200 simulations with the optimized parameters (median −0.016), and at the most anticorrelated settings, 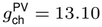 (median −0.095) and 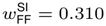 (median −0.080). The dashed line is the empirical median, the dotted line zero, and the colored line the median of each simulated distribution.

### Knockout analysis identifies components required by the fitted model

To identify which model components are essential for the three optimization targets, we performed knockout analysis by selectively removing specific elements (Figure 5).

**Figure 5.**
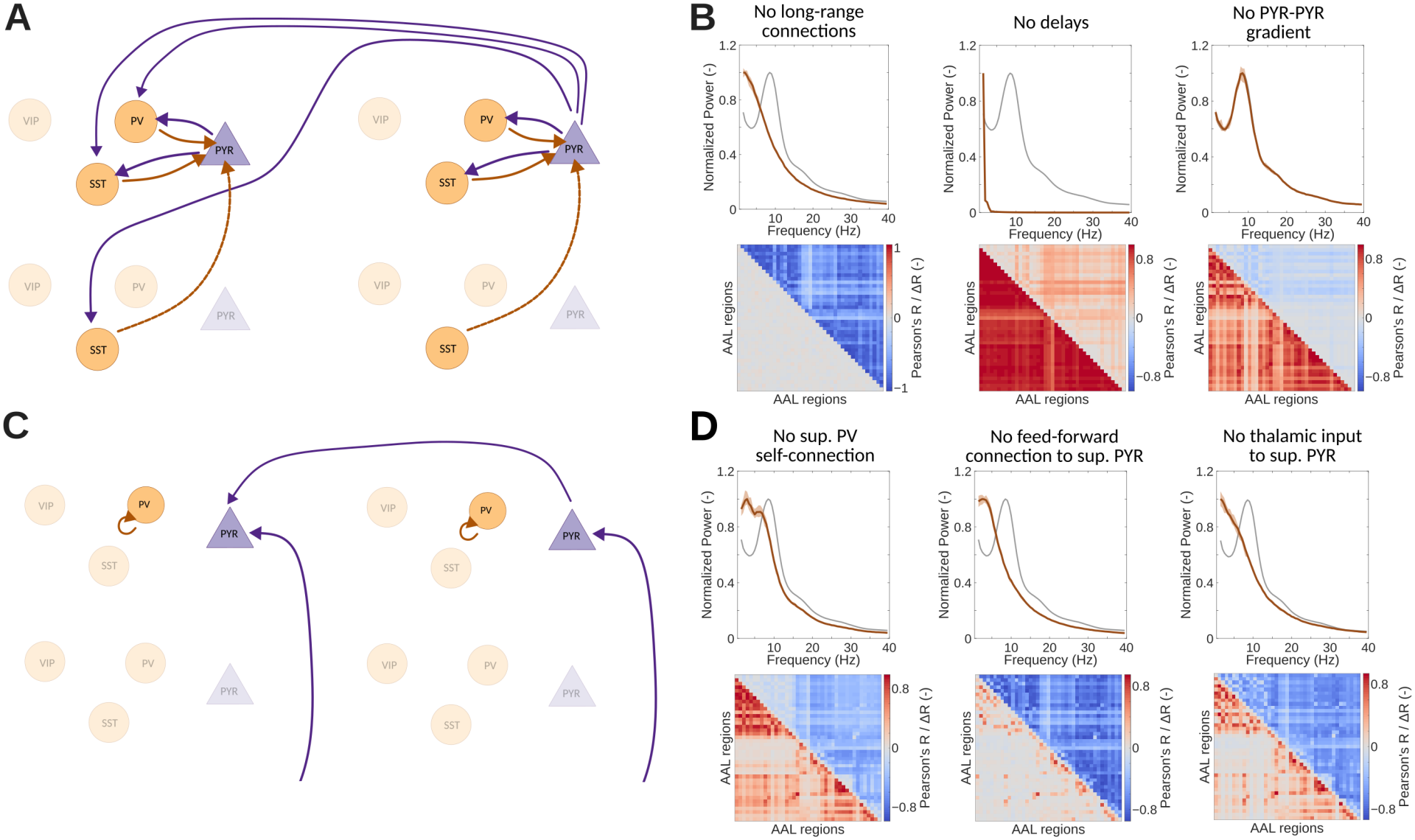
Knockout analysis. (A) Local and inter-areal critical connections whose removal destabilizes the model. (**B**) Sensitive elements of the model. Left: removing long-range connections; middle: removing conduction delays; right: removing the PYR-PYR hierarchy gradient of self-excitation. (**C**) All sensitive connections that substantially alter model output quality. (**D**) Posterior EEG power spectra and BOLD functional connectivity for the three most sensitive connections. In the spectral plots in **B** and **D**, the grey line is the posterior EEG spectrum of the optimized model and the brown line the mean across knockout simulations (shaded area: min-max range). In every connectivity matrix in **B** and **D**, the lower triangle shows the BOLD functional connectivity of the knockout model and the upper triangle the difference from the optimized model (knockout minus optimized).

Five local microcircuit connections were critical for model stability. Their removal caused the model to fail to converge or produce qualitatively incorrect dynamics (Figure 5A). These critical connections involved PYR-PV and PYR-SST loops in the superficial layer, as well as a single interlayer connection from deep SST to superficial PYR. Three network-level feedforward connections were also critical, targeting superficial PV and both superficial and deep SST populations.

At the network level, removal of all long-range connections (disconnecting the model) predictably caused loss of structure in the simulated functional connectivity matrix (resulting in uncorrelated noise) but also eliminated the alpha frequency peak in EEG spectra (Figure 5B, left). Removing delays increased overall functional connectivity and shifted the EEG spectrum to slow frequencies, consistent with the previously reported sensitivity analysis (Figure 5B, middle). Another sensitive manipulation involved removing the local heterogeneity gradient of PYR neurons, which did not alter the posterior EEG spectra but caused slight changes in functional connectivity (Figure 5B, right). Removing the hierarchical gradient of PV or SST output made the model unstable in all simulations, in line with the surrogate map test (Table 1), whereas removing the gradient of the thalamic input left the three fits unchanged.

**Table 1.**
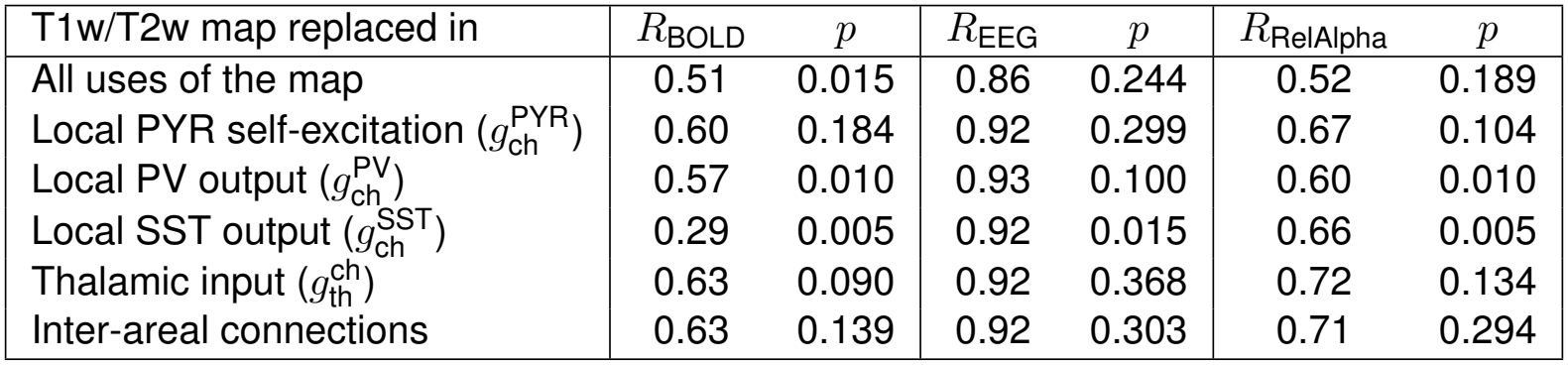
Surrogate maps of the cortical hierarchy. The T1w/T2w map was replaced by surrogate maps preserving its spatial autocorrelation, at each use of the map separately and at all uses at once, with 200 surrogate maps per condition and 200 simulations per map. Fits are the median across the surrogate maps that retained a stable regime. The measured map gives *R*_BOLD_ = 0.63, *R*_EEG_ = 0.92 and *R*_RelAlpha_ = 0.72. The Monte Carlo *p*-value is (1 + *m*)*/*(*N* + 1), where *m* counts surrogate maps reaching the measured-map fit and *N* is the total number of surrogate maps in the condition. The *p*-values are uncorrected for multiple comparisons.

| T1w/T2w map replaced in | *R*<sub>BOLD</sub> | *p* | *R*<sub>EEG</sub> | *p* | *R*<sub>RelAlpha</sub> | *p* |
|---|---|---|---|---|---|---|
| All uses of the map | 0.51 | 0.015 | 0.86 | 0.244 | 0.52 | 0.189 |
| Local PYR self-excitation (*g*<sub>ch</sub><sup>PYR</sup>) | 0.60 | 0.184 | 0.92 | 0.299 | 0.67 | 0.104 |
| Local PV output (*g*<sub>ch</sub><sup>PV</sup>) | 0.57 | 0.010 | 0.93 | 0.100 | 0.60 | 0.010 |
| Local SST output (*g*<sub>ch</sub><sup>SST</sup>) | 0.29 | 0.005 | 0.92 | 0.015 | 0.66 | 0.005 |
| Thalamic input (*g*<sub>th</sub><sup>ch</sup>) | 0.63 | 0.090 | 0.92 | 0.368 | 0.72 | 0.134 |
| Inter-areal connections | 0.63 | 0.139 | 0.92 | 0.303 | 0.71 | 0.294 |

Removing three additional connections (Figure 5C) did not cause model instability but resulted in substantial changes in BOLD functional connectivity and EEG power spectra. Superficial PV self-connection removal shifted EEG power to slower frequencies, eliminating the alpha peak and causing substantial changes in simulated functional connectivity (Figure 5D). Feedforward connection to superficial PYR population removal also shifted EEG power to slower frequencies, eliminating the alpha peak and disrupting the BOLD functional connectivity pattern. Similar changes appeared when removing constant thalamic input to the superficial PYR population, so the alpha peak, the BOLD functional connectivity pattern and the overall dynamics of the model all depend on the superficial PYR population.

### The fitted model depends on the spatial pattern of the T1w/T2w gradient in the local inhibitory circuits

The T1w/T2w map enters the model in the local scaling of PYR self-excitation, of PV output and of SST output, in the thalamic input, and in the inter-areal connections. To test the spatial specificity of the T1w/T2w-defined gradient, we replaced it by surrogate maps that preserve its spatial autocorrelation (Burt et al., 2020), at each of these uses separately and at all uses at once, with 200 simulation runs per map (Table 1). With a surrogate map in the local scaling of SST or PV output, the model lost its stable regime for almost every map (stable for 3 of 200 maps for SST and 24 of 200 for PV), and the few maps that remained stable fitted BOLD functional connectivity and the relative alpha power distribution worse than the measured map (*p* = 0.005 for SST and *p* = 0.010 for PV, for both fits), and for SST also the EEG spectrum (*p* = 0.015). Surrogate maps in the local scaling of PYR self-excitation, in the thalamic input and in the inter-areal connections left the model stable for most or all maps and the three fits within the surrogate distribution. A surrogate map at all uses at once left the model stable for most maps and lowered only the fit to BOLD functional connectivity (*p* = 0.015). The same surrogate map at every use thus disturbed the model far less than a surrogate map in the PV or SST scaling alone.

### Model insights into cortical organization and dynamics

The model also predicts EEG power topographies in the bands that were not fitted, and gives quantities that cannot be measured with non-invasive neuroimaging, population-specific firing rates and local microcircuit FC. To see what shapes these quantities, we correlated them with the cortical hierarchy (T1w/T2w) and with structural node strength, and to see how they map onto resting-state networks, we correlated them with the seven networks of the Yeo atlas (Yeo et al., 2011), with significance evaluated against 10,000 BrainSMASH surrogates (Burt et al., 2020) that preserve spatial autocorrelation. Simulated band power followed the hierarchy. Delta was anticorrelated with T1w/T2w (*r*_s_ = −0.78, *q <* 0.05) with highest values in frontal regions, while beta and gamma were positively correlated (beta: *r*_s_ = 0.92; gamma: *r*_s_ = 0.93; both *q <* 0.05) with maxima in occipital and sensorimotor regions; alpha showed the same direction as beta and gamma but did not survive correction (*r*_s_ = 0.71, *q* = 0.15) (Supplementary Figure S3). Firing rates of both pyramidal and interneuron populations correlated positively with node strength, so structural hubs showed higher mean activity and greater firing-rate variability. The correlations of every population with T1w/T2w, node strength and the seven Yeo networks, with FDR-corrected significance, are given in Supplementary Figure S4B. Local microcircuit FC likewise correlated mainly with node strength rather than with T1w/T2w, and was highest in mid-hierarchy areas, indicating a nonmonotonic relationship between hierarchical position and local coupling (Supplementary Figure S5C). The superficial PV/SST mean firing rate ratio tracked the hierarchy closely (*r*_s_ = 0.96 across the 41 areas, *p <* 0.001, 10,000 BrainSMASH surrogates; Supplementary Figure S5B). Lower-hierarchy sensory areas showed relatively stronger superficial PV activity, while higher-hierarchy areas showed the reverse.

## Discussion

The whole-brain model introduced here can be tuned to reproduce group-averaged BOLD functional connectivity, posterior EEG power spectra and the spatial distribution of alpha power at the same time. Since the alpha-BOLD coupling spatially follows cortical gradients (Jiricek et al., 2026), we asked whether a model built along the cortical hierarchy and fitted to these three targets is enough to produce the anticorrelation as well. At the fitted parameters the local anticorrelation in the superior occipital gyrus is weaker than in the empirical data, and the model does not reproduce the whole-brain pattern of the occipital alpha correlate (Goldman et al., 2002; Laufs et al., 2003; Mantini et al., 2007; Jiricek et al., 2025). The local anticorrelation reaches its empirical strength for two of the 27 parameters, but only at values away from the fitted optimum, at the cost of the three fits.

### Comparison with previous whole-brain modeling approaches

Previous EEG-fMRI whole-brain models each made different compromises in representing neural dynamics. Schirner et al. (2018) fitted BOLD time series directly by injecting empirical EEG as input rather than generating oscillations endogenously, precluding investigation of mechanisms underlying EEG generation itself. Pang and Robinson (2018) compared EEG and BOLD across separate recordings rather than resolving their coupling within a session, making direct comparison to the classical EEG-BOLD relationship difficult. The present model generates both signals endogenously, and its alpha-BOLD coupling is evaluated against, but not fitted to, the time-resolved correlation between the alpha-band envelope and the BOLD time series.

The model builds upon the Wilson-Cowan framework (Wilson and Cowan, 1972), adapted from the eight-population microcircuit model of Hahn et al. (2022), which itself draws on empirical connectivity patterns from Jiang et al. (2015). We extend this foundation by incorporating cortical hierarchy through MRI-derived T1w/T2w gradients (Burt et al., 2018; Demirtaş et al., 2019), which modulate both local microcircuit properties and the balance of feedforward versus feedback inter-areal connections (Markov et al., 2014; Mejias et al., 2016).

### Sensitivity and knockout analyses

Sensitivity analysis showed nonlinear parameter-output relationships, with several parameters showing clear optimal regimes where all three targets (BOLD FC, EEG spectra, relative EEG alpha power) simultaneously peak. Of the T1w/T2w-related parameters, the feedforward input weight to PYR neurons and the superficial/deep ratio of feedforward input affected all three targets, and the hierarchy scaling of PV output affected BOLD functional connectivity and the relative alpha topography. The remaining T1w/T2w-related parameters affected BOLD functional connectivity only, or none of the targets.

Knockout analysis showed five critical local connections whose removal destabilized the model, predominantly involving PYR-PV and PYR-SST loops that maintain excitation-inhibition balance (Pfeffer et al., 2013; Xue et al., 2014; Silberberg and Markram, 2007). The superficial PYR population was the most sensitive component. Disrupting its feedforward inputs eliminated alpha oscillations and degraded BOLD functional connectivity. The laminar origin of alpha remains debated. Some studies report alpha predominantly in deep layers (Van Kerkoerle et al., 2014), others predominantly in superficial layers (Halgren et al., 2019), so the model’s dependence on superficial PYR for alpha generation cannot be straightforwardly evaluated against empirical laminar data.

Two network-level manipulations changed the simulated signals. Removing structural connections eliminated both the functional connectivity structure and the alpha peak, while removing conduction delays increased overall functional connectivity and shifted the spectrum to slow frequencies. Inter-areal coupling and transmission delays therefore shape both the oscillatory dynamics and the functional connectivity of the model (Deco et al., 2009).

### Alpha-BOLD coupling in the model and in previous models

Models that reproduce the alpha-BOLD anticorrelation differ in how the two signals are obtained. In the model of Schirner et al. (2018) the EEG signal enters as input, so the relationship between the two modalities follows the data. In the laminar local model of Chien et al. (2025), the sign of the correlation depends on which layers the long-range input reaches, and both signs occur within one architecture. In the present model the sign depends on the parameters in the same way. The coupling turns negative when the hierarchy scaling of PV output is increased or the feedforward input is shifted towards the deep layers, both of which are shaped by the T1w/T2w gradient. The regime that produces it lies away from the fit to the three targets, which sets a limit on what a single fitted parameter set reproduces. The follow-up optimization with the coupling in the cost function did not find a parameter set that met all four criteria. Variability in the estimated coupling likely contributed. The three targets were fitted with one simulation per parameter set. The alpha-BOLD coupling of a single simulation, like that of a single subject, ranges from about − 0.3 to +0.25 around a median of −0.073 in the subjects and − 0.016 in the simulations (Figure 4B), so even the 20 simulations per parameter set of the follow-up optimization may have left substantial uncertainty in the estimate used for selection. A stable estimate would need about two orders of magnitude more simulations per parameter set than the original fit. This was beyond the scope of this work, whose question was whether the three targets and a model shaped by the cortical hierarchy suffice for the empirical alpha-BOLD coupling. We therefore do not claim that no parameter set with both the three fits and the coupling exists, only that our approach did not find one.

In the layered model of Mercadal et al. (2025) the anti-correlation is a property of the isolated column, arising from the coupling between alpha and gamma activity, and layer-specific targeting of inter-areal input sets the sign of BOLD correlations between areas instead. In the present model the laminar target of feedforward input carries the alpha-BOLD sign itself, and long-range input also reaches the inhibitory populations, which in their model it does not.

### Where the T1w/T2w gradient matters and what it imposes

The surrogate test shows where in the model the spatial pattern of the T1w/T2w map matters. Replacing it in the local scaling of PV or SST output by a map with the same spatial autocorrelation structure destabilizes the model in almost every case, whereas replacing it in the thalamic input or in the inter-areal connections leaves the three fits at the values obtained with the measured map. Replacing the map at all uses at once, in contrast, left the model stable and changed only the fit to BOLD functional connectivity. Together with the knockouts of the PV and SST gradients, this suggests that the model depends less on the measured spatial pattern itself than on the PV and SST populations being scaled by the same pattern. Removing the gradient from the PV or SST scaling altogether had the same effect, whereas removing it from the thalamic input did not. Interestingly, this analysis points to the same interneuron types as the knockout analysis, which found the PYR-PV and PYR-SST loops critical for stability.

Several of the spatial patterns are imposed by construction. The correlation between superficial PV/SST activity ratios and T1w/T2w (*r*_s_ = 0.96) follows from the map scaling the output weights of PV and SST, and the correlation of local microcircuit coupling with node strength follows from the structural connectome defining the inter-areal input. The hierarchical organization of band power, with delta decreasing and beta and gamma increasing along the hierarchy (*r*_s_ = − 0.78, 0.92 and 0.93), is most likely imposed by the given T1w/T2w structure as well. The PV/SST activity ratio across areas could be tested against multi-area electrophysiology.

### Model architecture choices and their implications

Several architectural decisions require justification. First, our two-layer approximation (superficial and deep) simplifies the canonical six-layer cortical microcircuit. This reduces biological detail, but it is enough to model the two main types of inter-areal connections, feedforward from the superficial layers and feedback from the deep layers (Markov et al., 2014). Second, we used a uniform transfer function across all populations and regions. Biological neurons have diverse input-output relationships, but a shared transfer function reduces the number of free parameters, while the populations remain distinct through their connectivity and time constants. For EEG, we compared the model to source-localized data (Oostenveld et al., 2011), which gives each area its own EEG time series, rather than projecting the simulated activity to the scalp through a forward model. This keeps the comparison at the level of areas, where the EEG-BOLD correspondence can be studied, which the sensor level would not allow. For BOLD, we relied on a canonical hemodynamic response function, avoiding the complexity of neurovascular coupling (Logothetis, 2008; Logothetis et al., 2001).

### Limitations

The model has several limitations. It covers the left hemisphere in 41 areas. This is a reasonable approximation, since the alpha-BOLD coupling and the other features studied here are largely symmetric between hemispheres (Goldman et al., 2002; Laufs et al., 2003; Jiricek et al., 2025), it halves the computational cost, and interhemispheric connections are difficult to model, as tractography underestimates them (Sinke et al., 2018) and recovers long-range connections unreliably in general (Thomas et al., 2014; Donahue et al., 2016). The model is fitted to group averages rather than to individual recordings. This is the natural first step, since it is not clear how much of the variation of the alpha-BOLD coupling between subjects is noise and how much reflects differences in brain activity (Gonçalves et al., 2006), but the model therefore says nothing about individual differences in the coupling. It uses a fixed hemodynamic response, although the response varies across brain regions (Handwerker et al., 2004), so region-specific vascular and physiological contributions to the BOLD signal are not represented and are a candidate source of the remaining mismatch in functional connectivity. The fit was obtained with one simulation per parameter set, which is enough for the three targets but, as discussed above, not for the alpha-BOLD coupling, which varies as widely across simulations as across subjects, far more than its mean (Figure 4A,B). The analysis of the coupling has limits of its own. The reported area, the superior occipital gyrus, was selected as the most anticorrelated area in the empirical data. The one-at-a-time sweep varies one parameter around the optimized set, because a joint sweep of 27 parameters is not feasible, and does not cover interactions between parameters. Parameter values at which the model diverged in every simulation could not be evaluated. All analyses start from a single parameter set, the best of 20 runs of the genetic algorithm. In the final population of the optimization, several parameter sets reached a fit close to the best one while differing from it in several parameters. The sensitivity, knockout and surrogate results therefore describe the neighborhood of one solution and not the set of all parameter sets that fit the three targets.

### Future directions

Several extensions follow from these results. The thalamic input is a static constant scaled by the hierarchy, whereas the thalamus is a dynamic partner of the cortex. Replacing it by thalamo-cortical loops would let the model address how thalamic activity shapes cortical rhythms and their coupling to BOLD. The model was fitted to resting-state data. Task-based paradigms, in which alpha power and BOLD change together in a known way, would test whether the components identified here hold beyond the resting state. The fit is to group averages. Once the alpha-BOLD coupling can be estimated reliably in single subjects, fitting individual structural connectivity, hierarchy maps and functional features would show which parameters carry individual differences. The parameter space has not been searched fully. A broader search, and an analysis of the other solutions found by the optimization and of their neighborhoods, would show which of the results reported here hold across all parameter sets that fit the three targets, and whether any of them also reproduces the alpha-BOLD coupling.

A whole-brain model built along the cortical hierarchy and generating both signals from the same population activity reproduces group-level EEG and fMRI features at the same time, but this fit alone does not reproduce the coupling between the two signals. In the model, the coupling changes with the hierarchy scaling of PV output and with the laminar target of feedforward input. Laminar recordings and interneuron-specific measurements could constrain these two parameters and help to find a parameter set that reproduces the coupling together with the three targets.

## Methods

### Model definition

To introduce the EEG-fMRI generative model, we adopted a well-established whole-brain modeling framework (Deco et al., 2009), using an SC matrix as a proxy for connection strength between local activity models of different brain areas, here implemented as a multipopulation Wilson-Cowan model (Wilson and Cowan, 1972; Hahn et al., 2022). In the *Local model* subsection, we define a local activity model incorporating realistic connectivity patterns and cortical hierarchy gradient. The *Inter-area connections* subsection describes the interareal connections based on SC and also on cortical hierarchy gradients approximating the definition of feedforward and feedback connections. Finally, in the *Forward models* subsection, we describe the forward models used to generate simulated EEG/LFP and BOLD signals from the whole-brain model outputs.

#### Local model

The local neural dynamics in our model follow the well-established Wilson-Cowan framework (Wilson and Cowan, 1972). Specifically, we adapted the eight-population model of Hahn et al. (2022) distinguishing layers 2/3 (superficial) and 5/6 (deep) of the cortical column with four distinct populations within each layer: pyramidal neurons (PYR), parvalbumin (PV), somatostatin (SST), and vasoactive intestinal polypeptide (VIP). Intra- and inter-layer connections, defined as an 8 *×* 8 connectivity matrix *C*, were also adopted from Hahn et al. (2022), based on Jiang et al. (2015). For each brain area *a*, the model dynamics in vector form are:

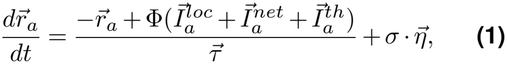

Where 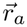 is a vector of firing rates, 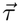 is a vector of time constants (the division is element-wise), uniform across brain areas and across the two layers within each cell type. This results in 4 parameters (*τ*_PYR_, *τ*_PV_, *τ*_SST_, *τ*_VIP_) subjected to the optimization procedure described further in the text. The input–output firing rate transfer function Φ is uniform across brain areas and cell population types and is defined as 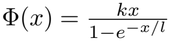 (Hahn et al., 2022), with the slope *k* and the offset *l* as free parameters. 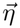 is Gaussian noise drawn independently for each brain area and cell population and is scaled by a free parameter *σ*, uniform across the entire network. The differential equations were integrated numerically using the Euler-Maruyama method, the forward Euler method with the noise term scaled by 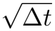, with a fixed time step of Δ*t* = 1 ms. The input from other cell populations within the brain area 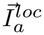 is further defined as:

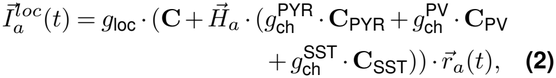

where free parameter *g*_loc_ scales the local connectivity matrix. We introduced cortical heterogeneity via the T1w/T2w gradient (Burt et al., 2018; Demirtaş et al., 2019; Sanz Perl et al., 2023) in the local connectivity. The T1w/T2w gradient 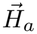 (see the T1w/T2w map section) serves as a proxy for three types of local connectivity heterogeneity. The first heterogeneity concerns the self-excitation weights of pyramidal neurons implemented as a change of diagonal values of the connectivity matrix **C** at diagonal positions corresponding to the PYR populations in both cortical layers. This was motivated by the strong correlation between T1w/T2w and pyramidal neuron spine count in monkeys (Burt et al., 2018). The implementation was done via **C**_PYR_, a negative copy of **C** with all values set to zero except the two diagonal positions corresponding to PYR populations. The other two gradients exploit the strong correlation between T1w/T2w and cortical maps of PV and SST gene expression (Burt et al., 2018), implemented via **C**_PV_, a copy, and **C**_SST_, a negative copy, of **C** retaining only the columns of the respective interneuron populations, that is the connection weights from the PV or SST population onto every population of the microcircuit (their output). The three heterogeneities are scaled by free parameters 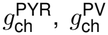, and 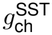, respectively.

With these signs, PYR self-excitation and SST output decrease and PV output increases with T1w/T2w. A connection whose sign would be reversed by this modulation was set to zero, which at the optimized parameters applied to PYR self-excitation in 18, PV output in 14 and SST output in 19 of the 41 areas.

#### Inter-area connections

The SC matrix, where each entry represents the estimated probability of reaching the target region from the seed region, defined connection strengths between brain areas, with axonal conduction delays playing a critical role in shaping network synchronization (Deco et al., 2009). Which populations serve as source or target remains largely unresolved, but at a coarse level at least two inter-areal connection types exist: feedforward connections originating in superficial pyramidal neurons and feedback connections originating in the deep layer (Markov et al., 2014; Mercadal et al., 2025; Mejias et al., 2016). Burt et al. (2018) showed that cortical hierarchy (Markov et al., 2014) correlates with the T1w/T2w ratio, making T1w/T2w a proxy for hierarchy-informed long-range connection definition. We first computed the pairwise hierarchy-level difference matrix 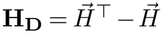, with 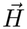 column vector, so that **H**_**D**_(*a, b*) is the T1w/T2w difference *H*_*b*_ *− H*_*a*_. To constrain total connection strengths to the SC matrix, we applied a sigmoid function 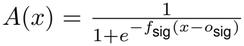 to each element of **H**_**D**_, following Hahn et al. (2022).

Finally, we defined the feedforward long-range pattern for each pair of areas as **FF** = *A*(**H**_**D**_), and the feedback long-range pattern as **FB** = 1− **FF**, ensuring **FF**(*a, b*) + **FB**(*a, b*) = 1 for all area pairs. *f*_sig_ controls the slope of the sigmoid, determining how feedforward and feedback connections are distributed across the T1w/T2w gradient; *o*_sig_ sets the overall bias toward feedforward or feedback connections. Both were free parameters. The network input to brain area *a* combines feedforward and feedback contributions:

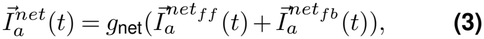

where the feedforward and feedback components are

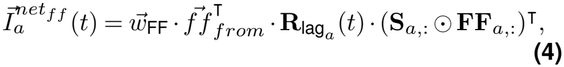

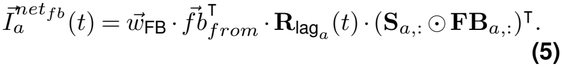

The 8 *×* 8 matrix 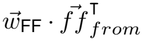 codes the feedforward connection weights. Here 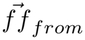 picks which source populations send their firing rate, and 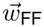 sets the input weights for the target populations in area *a*. Analogously, 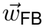 and 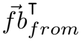 define feedback inter-areal connection weights. Based on Markov et al. (2014), feedforward connections originate in layer 2/3 pyramidal neurons and feedback connections in layer 5/6 pyramidal neurons. Since direct evidence for the specific target populations in both types of assumed inter-areal connection is limited, each of 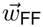 and 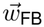 is set by five free parameters (10 in total). Four of them are the weights of the four cell types (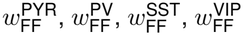, and analogously for feedback), shared by the superficial and the deep layer. The fifth, the superficial/deep ratio 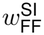, multiplies the superficial entries by 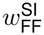 and the deep entries by 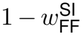. The resulting vector is normalized to a maximum of one. Parameter *g*_net_ scales the overall inter-areal connectivity strengths and is also subjected to optimization. **S** is a symmetric, unit-normalized structural connectivity matrix, and the term (**S**_*a*,:_ ⊙ **FF**_*a*,:_)^⊺^ is the feedforward long-range connectivity, giving how strongly each source area connects to area *a* through feedforward links (likewise **S** ⊙**FB** is the feedback long-range connectivity). Figure 6 shows the feedforward and feedback long-range patterns (**FF, FB**) and the corresponding long-range connectivity (**S**⊙ **FF**, **S** ⊙ **FB**).

**Figure 6.**
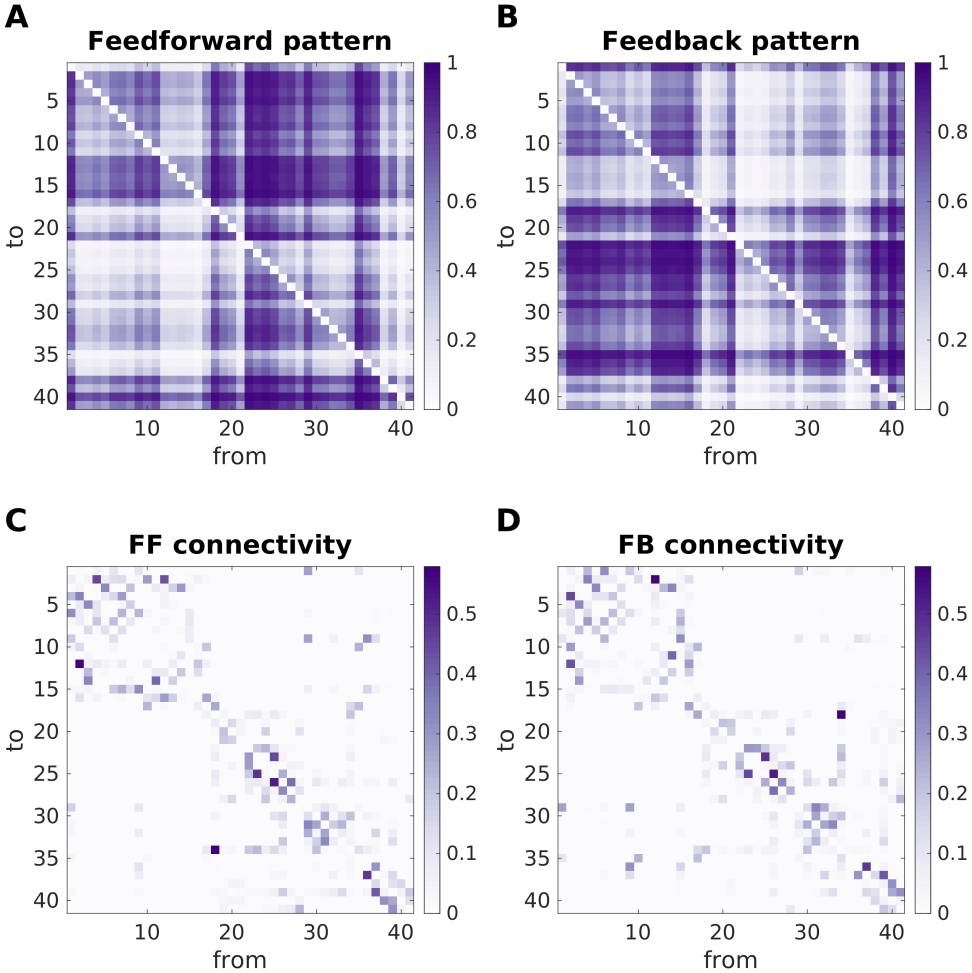
Feedforward/feedback long-range patterns and the resulting long-range connectivity. (**A**) Feedforward long-range pattern **FF** = *A*(**H**_**D**_). **(B)** Feedback long-range pattern **FB** = 1− **FF**. (**C**) Feedforward long-range connectivity **S**⊙ **FF**. (**D**) Feedback long-range connectivity **S** ⊙**FB**. Matrices are shown for the default sigmoid parameters (slope *f*_sig_ = 1, offset *o*_sig_ = 0); both are free parameters in the optimization. Rows index target areas, columns source areas (41 left-hemisphere AAL regions).

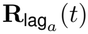 is a matrix of delayed firing rates, where each column contains the firing rates of all populations in source area *b*, evaluated at time *t− d* **L**_*ab*_, i.e., delayed by the axonal conduction time from *b* to *a*. Here **L**_*ab*_ is the conduction delay from source area *b* to target area *a*, given by the DWI tract length between them (see *DWI dataset*) divided by a uniform conduction velocity of 2 m/s, and the free parameter *d ∈* [0.1, 5] scales all delays to account for uncertainty in the effective propagation speed.

#### Thalamic input

We also considered thalamic input to each brain area of the model. A simple model of resting-state thalamic input is defined as:

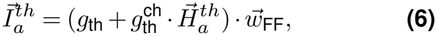

where 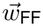 are the feedforward target weights, so thalamic and feedforward inputs share the same target populations. *g*_th_ scales the overall thalamic input strength; 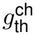 controls its cortical-hierarchy modulation through 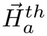, which is the T1w/T2w hierarchy vector range-normalized to [0, 1]. Sensory areas receive stronger thalamic input, as reflected in the T1w/T2w gradient (Burt et al., 2018).

#### Forward models

We computed the EEG/LFP variable for each brain area as the sum of all inputs (local and inter-areal) to superficial and deep PYR populations. All inter-areal (feedforward and feedback) and thalamic inputs were treated as excitatory, consistent with the glutamatergic nature of cortico-cortical and thalamocortical projections.

We derived the BOLD signal variable for each brain area by summing all excitatory inputs to all neuronal populations within the region, providing a simplified representation of Na-K pump activity, which is the primary contributor to energy consumption. We then convolved this signal with the canonical hemodynamic response function (HRF) (Friston et al., 1994), truncated to its first 10 seconds, to generate the simulated BOLD signals.

We used simplified forward models for both EEG and BOLD signals to keep focus on the core mechanisms rather than the details of signal generation. Adding more complex forward models would introduce additional free parameters, increasing model complexity and the risk of overfitting without necessarily improving the mechanistic understanding we aimed for.

### Empirical data

#### EEG-fMRI dataset

We used simultaneous EEG-fMRI data from 72 healthy subjects (mean age 31.4 years, range 18.3-50.6; 36 males, 36 females) acquired at the Central European Institute of Technology (CEITEC), Brno, Czech Republic. Data were acquired during a 20-minute resting-state session with eyes closed on a 3T Siemens Prisma scanner. BOLD fMRI data were acquired using multiband, multi-echo EPI (TR = 650 ms; TE = 14.60/33.56/52.52 ms; 48 slices; 3 mm slice thickness) sequence. EEG was recorded continuously using a 256-channel MR-compatible EGI HydroCel Geodesic Sensor Net sampled at 1000 Hz, with simultaneous recording of ECG and respiration.

The study was approved by the ethics committee of Masaryk University and was conducted in accordance with the Declaration of Helsinki. All participants provided written informed consent to participate in the study.

Full details on data acquisition and preprocessing are provided in Jiricek et al. (2025). Briefly, fMRI preprocessing included spatial realignment using SPM12 (Penny et al., 2011), echo fusion using tSNR weighting, RETROICOR physiological noise correction (Glover et al., 2000), and orthogonalization against confounds (motion parameters, WM/CSF principal components and slow drifts with periods above 128 s). EEG preprocessing included FASTR gradient artifact removal (Niazy et al., 2005), adaptive optimal basis set ballistocardiogram correction (Marino et al., 2018), noisy channel interpolation, bandpass filtering (1-80 Hz), ICA-based artifact removal (EOG, EMG) (Delorme and Makeig, 2004), and average re-referencing. BOLD fMRI time series as well as source-level EEG time series were downsampled to 90 AAL atlas regions by averaging, from which 41 left hemisphere regions were selected for modeling (Supplementary Table S2). These are all left hemisphere regions except the caudate, putamen, pallidum and thalamus, which do not have the layered structure of the local model. The thalamus is represented by the thalamic input to every area.

We computed the power spectrum of every area from the source-level EEG, which was bandpass filtered to 1-40 Hz before source reconstruction, using the short-time Fourier transform (STFT, 2-second Hann windows, 75% overlap) and took the median across windows. We calculated relative alpha power as the power of the 8-12 Hz bandpass filtered signal divided by the power of the 1-40 Hz signal over the whole recording. We averaged posterior EEG spectra across the five regions with highest relative alpha power. We computed BOLD functional connectivity as the Pearson correlation between regional time series. The three features were averaged across subjects to obtain group-level optimization targets. We further computed the EEG-BOLD correlation between the alpha-band envelope (Hilbert envelope of the 8-12 Hz filtered EEG, convolved with the canonical hemodynamic response function and resampled to the

BOLD sampling rate) and the BOLD time series of every area, after bandpass filtering both signals to 0.008-0.09 Hz. This correlation was not an optimization target and is summarized as the median across subjects.

#### DWI dataset

We used publicly available structural connectivity (SC) matrices derived from diffusion-weighted imaging (DWI) data from 88 healthy subjects Škoch et al. (2022). Individual SC matrices were constructed using whole-brain probabilistic tractography combined with the AAL atlas, yielding 90 *×*90 matrices. Each entry **S**_*ij*_ represents the estimated probability of reaching target region *j* from seed region *i*. For the present study, the 88 subject-level matrices were averaged, normalized by their maximum value, and symmetrized to obtain a single group-level SC matrix used in the model, so the order of the indices is immaterial.

The tract length matrix was obtained from the same DWI dataset by averaging tractography-derived matrices from 75 healthy control subjects. Each entry represents the distance, in millimeters, between pairs of AAL regions, and is converted to conduction delays as described in the Inter-area connections section.

#### T1w/T2w map

We obtained cortical hierarchy values from group-averaged MRI-derived T1-weighted/T2-weighted (T1w/T2w) ratio values from the precomputed map of Burt et al. (2018). These values are defined on the HCP Multi-Modal Parcellation (MMP) atlas (Glasser et al., 2016) and were interpolated to AAL regions by computing a weighted average of MMP parcel values, weighted by the fractional voxel overlap between each AAL region and the MMP parcels in MNI space. The T1w/T2w ratio correlates with myelin content, pyramidal neuron spine density, gene expression patterns of parvalbumin (PV) and somatostatin (SST) inhibitory interneurons (Burt et al., 2018). We extracted values for the 41 left hemisphere AAL regions and z-scored them to produce the hierarchy vector 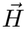 We used this vector to modulate three aspects of local connectivity: pyramidal self-excitation strength (implementing hierarchical timescales), PV column connectivity, and SST column connectivity, each scaled by independent parameters 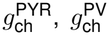, and 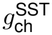, respectively. We also used the same hierarchy values, range-normalized to [0, 1] (as 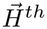, with a free parameter 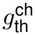), to modulate thalamic input strength, implementing the principle that sensory areas (high T1w/T2w ratio) receive stronger thalamic drive.

### Parameter optimization

The model contains 27 free parameters (see Supplementary Table S1): (1) local connectivity scaling (*g*_loc_), (2-4) hierarchy-dependent local connectivity modulation for pyramidal, PV, and SST populations ( 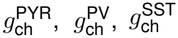), (5) inter-regional connectivity scaling (*g*_net_), (6-7) sigmoid parameters defining feedforward/feedback inter-regional connections (*f*_sig_, *o*_sig_), (8) conduction delay scaling (*d*), (9-12) time constants for PYR, PV, SST, and VIP populations (*τ*_PYR_, *τ*_PV_, *τ*_SST_, *τ*_VIP_, applied to both superficial and deep layers), (13) noise amplitude (*σ*), (14-15) thalamic input strength and hierarchy modulation 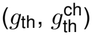, (16-20) feedforward target weights for PYR, PV, SST, VIP populations and superficial/deep layer ratio 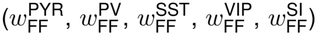, (21-25) feedback target weights with the same structure 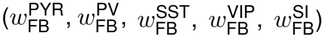, and (26-27) transfer function slope and offset (*k, l*).

#### Genetic algorithm

We performed optimization using MATLAB’s genetic algorithm (ga) with population size 200 and a maximum of 400 generations, running in parallel on 60 CPU cores. A run was stopped manually once the best fitness had reached a plateau. Each fitness evaluation involved a 600-second simulation, with the first 20 seconds discarded as transient and the last 5 seconds discarded to avoid filter edge effects. The fitness function combined three weighted objectives into a single value:

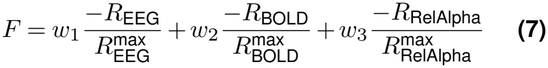

where *R*_BOLD_ is the Pearson correlation between simulated and empirical BOLD functional connectivity (upper triangle), *R*_EEG_ is the mean, over the five posterior regions with the highest relative alpha power (posterior cingulate, calcarine, cuneus, superior occipital and middle occipital), of the correlation between the simulated and the empirical EEG power spectrum of each region, and *R*_RelAlpha_ is the correlation between simulated and empirical spatial distributions of relative alpha power across regions. Weights *w* = [0.446, 0.465, 0.089] were set proportional to precision, the inverse median absolute deviation of 50 individual simulation fits, and normalized to sum to one, to stabilize the optimization search by emphasizing more reliable fitness components. The best correlation obtained for each target, 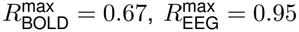 and 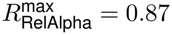, was obtained from a separate optimization of the model to that target alone, and these values were used to normalize the fits in the combined optimization. The negative signs are used because the GA is formulated as a minimization algorithm, so they convert the original maximization problem into a minimization one. The optimization was run 20 times, and the best fit was selected as the parameter set with the lowest *F* in the last generation across all runs. The optimization also varied a weight of the PV populations in the EEG readout, which had no effect on the simulated signals because the EEG was read out from the PYR populations, so we did not repeat the many hours of optimization without it and do not list it among the 27 model parameters.

#### Follow-up optimization with the alpha-BOLD coupling

To test whether a negative occipital alpha-BOLD coupling can be obtained without losing the fit to the three targets, we ran a second genetic algorithm with population size 200 and a maximum of 100 generations, with the initial population built around the optimized parameter set (the optimized set itself, single- and multi-parameter perturbations of it, and random draws from the parameter ranges). The cost function added the alpha-BOLD correlation of the superior occipital gyrus to the combined fit of the original three targets, with the combined fit of the three targets passed through a steep sigmoid that penalized a combined fit below about 0.90 (0.94 at the optimized parameter set). Each individual was evaluated as the mean over 20 simulations with distinct noise seeds. The optimization did not converge to a parameter set that would satisfy all four criteria and is not analyzed further.

### Model evaluation

#### Group-level statistics across simulations

Using the best-performing parameter set, we ran 200 independent simulations with different noise realizations and the same simulation length as for the optimization procedure (600 seconds, of which the first 10 seconds, and the last 5 seconds of the BOLD signal, were discarded). For each simulation, we computed BOLD FC, EEG power spectra and relative alpha power distributions following the same steps as for the empirical data, except that relative alpha power was taken from the spectrum as the power between 8 and 12 Hz divided by the power between 1 and 40 Hz. The three targets were then averaged across the 200 simulations and correlated with the empirical targets, giving *R*_BOLD_, *R*_EEG_ and *R*_RelAlpha_. Each is a Pearson correlation between the simulated and the empirical quantity, computed over the upper triangle of the connectivity matrices (820 pairs), over the spectrum averaged across the five regions with the highest relative alpha power (77 frequency bins between 1.5 and 39.5 Hz), and over the 41-region maps of relative alpha power. For group-level evaluation, the EEG fit is therefore the correlation between the two spectra averaged across the five regions. During optimization, the EEG fit is the mean of the five region-wise spectral correlations. The same three group-level definitions are used for the fits in the alpha-BOLD sweep and in the surrogate map test (Table 1). In the sensitivity and knockout analyses, the fits were computed for each simulation as in the optimization and then averaged across simulations.

#### Alpha-BOLD coupling

For each simulation, the alpha-band envelope of every area was obtained as the Hilbert envelope of the 8-12 Hz bandpass-filtered EEG signal, convolved with the canonical hemodynamic response function and, together with the simulated BOLD signal of every area, resampled to 10 Hz and bandpass filtered to 0.008-0.09 Hz. We report two quantities. The first is the alpha-BOLD coupling of the superior occipital gyrus, the Pearson correlation between its alpha-band envelope and its BOLD signal, summarized as the median across 200 simulations at the optimized parameter set and tested against zero with a one-sided Wilcoxon signed-rank test. The empirical coupling was tested against zero across the 72 subjects in the same way. The simulated and empirical couplings were compared with a two-sided Mann-Whitney U test. The second is the occipital alpha correlate of BOLD, the correlation of the alpha-band envelope of the five areas with the highest relative alpha power with the BOLD signal of every area, averaged over the five, giving one map across the 41 areas. This map was compared with its empirical counterpart by Spearman correlation, with the one-sided *p*-value computed as (1 + *m*)*/*(*N* + 1) over *N* = 10,000 BrainSMASH surrogates of the empirical map (Burt et al., 2020), generated as described for the surrogate maps below.

#### Sensitivity analysis

We performed a one-at-a-time sensitivity analysis by varying each of the 27 parameters across its optimization range in 30 equally spaced steps while keeping the remaining parameters at their optimized values, with 200 simulations at every setting. For each simulation we evaluated the fits to the three optimization targets (*R*_BOLD_, *R*_EEG_ and *R*_RelAlpha_, Pearson correlations as defined for the optimization above) and averaged them across the simulations of each setting. For each parameter and target we computed the variance of the fit across the settings of that parameter above its lower bound and divided it by the sum of these variances over all 27 parameters, giving a relative sensitivity per parameter and target that sums to one across parameters. We further analyzed frequency-specific effects on EEG spectra, connection-specific effects on BOLD FC, and region-specific effects on relative alpha power distributions, by assessing the effect of each parameter on each frequency bin, connection strength and brain area in the same way, always normalized by the total variance across all parameters. For the frequency-specific analysis, the spectrum of each of the five posterior areas was normalized to unit total power between 1 and 40 Hz, so that it reflects the spectral shape rather than the overall power, and the normalized spectra were averaged over the five areas.

The alpha-BOLD coupling of the superior occipital gyrus was evaluated at every setting of the same sweep, from a separate set of 200 simulations with a different noise seed for every simulation, summarized by its median across simulations and tested against zero with a one-sided Wilcoxon signed-rank test. The *p*-values of all settings were corrected by the Benjamini-Hochberg procedure (Benjamini and Hochberg, 1995) and reported as *q*. At the 136 settings at which all 200 simulations of the sensitivity analysis above diverged, we ran 25 simulations instead of 200, and all of them diverged as well.

#### Knockout analysis

To identify critical model components, we systematically removed individual connections (one at a time) from the local 8 *×*8 microcircuit, feedforward/feedback inter-areal, and thalamic input connections. For each removal, we ran 10 simulations and assessed the quality of model output by the same approach as for the sensitivity analysis. Connections were classified as critical when at least one of the 10 simulations diverged, as sensitive when the removal clearly lowered the fits (*R*_EEG_ 0.83-0.86, *R*_BOLD_ 0.42-0.53 and *R*_RelAlpha_ 0.34-0.58, against 0.90, 0.62 and 0.71 for the optimized model), and otherwise as nonessential (*R*_EEG_ 0.89-0.92, *R*_BOLD_ 0.58-0.64 and *R*_RelAlpha_ 0.64-0.73). We also tested broader removals, namely setting the structural connectivity to zero (isolated nodes), removing the conduction delays, and removing each use of the hierarchical gradient separately (PYR self-excitation, PV output, SST output and thalamic input), also with 10 simulations per removal.

#### Surrogate maps of the cortical hierarchy

Surrogate T1w/T2w maps were generated with BrainSMASH (Burt et al., 2020) from the measured values of the 41 areas, using a precomputed matrix of distances between the AAL areas (provided in the code repository), an exponential variogram kernel, 40 distance bins and resampling from the measured values, so that each surrogate map preserves the spatial autocorrelation and the value distribution of the measured map. Every surrogate map passed through the same normalization as the measured map, and was inserted at one use of the map at a time and, in a further condition, at all uses at once, with the remaining parameters kept at their optimized values. For each surrogate map we ran 200 simulations with the same noise seeds as for the measured map. A surrogate map entered the analysis once all 200 of its simulations were available, and counted as stable when at least one simulation remained stable; the three target fits were computed from the stable simulations alone, when at least five of them remained. Maps without a stable regime were counted as not reaching the fit of the measured map. The reported Monte Carlo *p*-value is (1 +*m*)*/*(*N* + 1) with *m* the number of surrogate maps reaching the fit of the measured map and *N* the number of surrogate maps in that condition.

#### Model insights

Beyond validation, we analyzed properties of the model variables. We computed relative power of the simulated EEG in canonical frequency bands (delta 1-4 Hz, theta 4-8 Hz, alpha 8-12 Hz, beta 12-30 Hz, gamma 30-40 Hz) for each region. Additionally, we extracted population-specific firing rate statistics (mean and standard deviation) and computed the PV/SST mean firing rate ratio in superficial and deep layers separately as an index of interneuron balance across the brain. Local microcircuit functional connectivity was computed as Pearson correlation between population firing rate time series within each region. We correlated these metrics (Spearman correlation) with anatomical features (T1w/T2w hierarchy, node strength) and functional network masks using the 7-network Yeo parcellation (Yeo et al., 2011) mapped on the AAL atlas regions. To assess the relationship between each model variable and the T1w/T2w and node-strength maps, we computed two-sided p-values against 10,000 BrainSMASH surrogate maps generated from the Euclidean distances between area centroids with the default settings (exponential variogram kernel, 25 distance bins, no resampling). To correct for multiple comparisons, p-values were further adjusted using a false discovery rate (FDR) procedure (Benjamini and Hochberg, 1995), applied separately within each feature group (EEG bands, firing-rate populations, and microcircuit connection types). Brain maps were rendered using BrainNet Viewer (Xia et al., 2013).

## Author contributions

**Stanislav Jiricek:** Data curation, Formal analysis, Investigation, Methodology, Software, Validation, Visualization, Writing – original draft, Writing – review & editing. **Vincent S.C. Chien:** Data curation, Formal analysis, Investigation, Methodology, Software, Validation, Visualization, Writing – original draft, Writing – review & editing. **Helmut Schmidt:** Conceptualization, Methodology, Resources, Supervision, Writing – original draft, Writing – review & editing. **Vlastimil Koudelka:** Conceptualization, Formal analysis, Investigation, Methodology, Resources, Supervision, Validation, Writing – original draft, Writing – review & editing. **Radek Marecek:** Data curation, Methodology, Software, Writing – original draft, Writing – review & editing. **Stella M. Sánchez:** Data curation, Formal analysis, Investigation, Methodology, Software, Validation, Visualization, Writing – original draft, Writing – review & editing. **Dante Mantini:** Methodology, Software, Writing – original draft, Writing – review & editing. **Jaroslav Hlinka:** Conceptualization, Funding acquisition, Investigation, Methodology, Project administration, Resources, Supervision, Validation, Writing – original draft, Writing – review & editing.

## Acknowledgment

We acknowledge the core facility MAFIL supported by the Czech-BioImaging large RI project (LM2018129 funded by MEYS CR) for their support with obtaining scientific data presented in this paper. Computational resources were provided by the e-INFRA CZ project (ID: 90254), supported by the Ministry of Education, Youth and Sports of the Czech Republic. The T1w/T2w map was derived from data provided by the Human Connectome Project, WU-Minn Consortium (Principal Investigators: David Van Essen and Kamil Ugurbil; 1U54MH091657) funded by the 16 NIH Institutes and Centers that support the NIH Blueprint for Neuroscience Research; and by the McDonnell Center for Systems Neuroscience at Washington University. We would like to express our gratitude to Marco Marino, Gaia Taberna, and Jessica Samogin for their contributions to EEG preprocessing and forward modeling software development.

## Data and Code Availability

The SC matrix and T1w/T2w hierarchy data are publicly available from the respective original publications (Škoch et al., 2022; Burt et al., 2018). The whole-brain model simulation code, optimization, and the analysis scripts are available at https://github.com/cobragroup/EEG-fMRI-WBM, together with the group-averaged empirical targets, the derived empirical values used in the statistical tests, and the summarized simulation outputs from which all figures, tables and reported values can be reproduced.

## Supplementary Information

**Table S1.** List of all free parameters used in the model, along with their lower and upper bounds, the value obtained by the optimization, and descriptions.

| **Parameter** | **Lower Bound** | **Upper Bound** | **Fitted value** | **Description** |
|---|---|---|---|---|
| *g*<sub>loc</sub> | 0 | 200 | 10.79 | Global scaling of local synaptic connections |
| *g*<sub>ch</sub><sup>PYR</sup> | 0 | 20 | 5.43 | Heterogeneity scaling for PYR self-excitation |
| *g*<sub>ch</sub><sup>PV</sup> | 0 | 20 | 2.38 | Heterogeneity scaling for PV output |
| *g*<sub>ch</sub><sup>SST</sup> | 0 | 20 | 15.23 | Heterogeneity scaling for SST output |
| *g*<sub>net</sub> | 0 | 20 | 3.69 | Scaling of inter-areal network input |
| *f*<sub>sig</sub> | 0 | 10 | 3.61 | Slope of FF/FB sigmoid function |
| *o*<sub>sig</sub> | -4 | 4 | -2.53 | Offset of FF/FB sigmoid function |
| *d* | 0.1 | 5 | 3.27 | Delay matrix scaling |
| *τ*<sub>PYR</sub> | 0.005 | 0.05 | 0.0370 | Time constant for PYR populations |
| *τ*<sub>PV</sub> | 0.005 | 0.05 | 0.0391 | Time constant for PV populations |
| *τ*<sub>SST</sub> | 0.005 | 0.05 | 0.0483 | Time constant for SST populations |
| *τ*<sub>VIP</sub> | 0.005 | 0.05 | 0.0495 | Time constant for VIP populations |
| *σ* | 0 | 20 | 15.79 | Noise amplitude |
| *g*<sub>th</sub> | 0 | 20 | 9.13 | Baseline thalamic input strength |
| *g*<sub>th</sub><sup>ch</sup> | 0 | 20 | 2.19 | Gradient scaling of thalamic input across cortex |
| *w*<sub>FF</sub><sup>PYR</sup> | 0 | 1 | 0.32 | FF input weight to PYR populations |
| *w*<sub>FF</sub><sup>PV</sup> | 0 | 1 | 0.81 | FF input weight to PV populations |
| *w*<sub>FF</sub><sup>SST</sup> | 0 | 1 | 0.34 | FF input weight to SST populations |
| *w*<sub>FF</sub><sup>VIP</sup> | 0 | 1 | 0.27 | FF input weight to VIP populations |
| *w*<sub>FF</sub><sup>SI</sup> | 0 | 1 | 0.74 | FF input weight, superficial/deep layer ratio |
| *w*<sub>FB</sub><sup>PYR</sup> | 0 | 1 | 0.40 | FB input weight to PYR populations |
| *w*<sub>FB</sub><sup>PV</sup> | 0 | 1 | 0.53 | FB input weight to PV populations |
| *w*<sub>FB</sub><sup>SST</sup> | 0 | 1 | 0.78 | FB input weight to SST populations |
| *w*<sub>FB</sub><sup>VIP</sup> | 0 | 1 | 0.78 | FB input weight to VIP populations |
| *w*<sub>FB</sub><sup>SI</sup> | 0 | 1 | 0.58 | FB input weight, superficial/deep layer ratio |
| *k* | 0.1 | 10 | 0.67 | Slope of firing rate transfer function Φ(*x*) |
| *l* | 0 | 10 | 0.81 | Offset of firing rate transfer function Φ(*x*) |

**Table S2.** The 41 left hemisphere areas of the AAL atlas included in the model.

| **No.** | **Area** | **AAL label** |
|---|---|---|
| 1 | Precentral gyrus | Precentral_L |
| 2 | Superior frontal gyrus, dorsolateral | Frontal_Sup_L |
| 3 | Superior frontal gyrus, orbital part | Frontal_Sup_Orb_L |
| 4 | Middle frontal gyrus | Frontal_Mid_L |
| 5 | Middle frontal gyrus, orbital part | Frontal_Mid_Orb_L |
| 6 | Inferior frontal gyrus, opercular part | Frontal_Inf_Oper_L |
| 7 | Inferior frontal gyrus, triangular part | Frontal_Inf_Tri_L |
| 8 | Inferior frontal gyrus, orbital part | Frontal_Inf_Orb_L |
| 9 | Rolandic operculum | Rolandic_Oper_L |
| 10 | Supplementary motor area | Supp_Motor_Area_L |
| 11 | Olfactory cortex | Olfactory_L |
| 12 | Superior frontal gyrus, medial | Frontal_Sup_Medial_L |
| 13 | Superior frontal gyrus, medial orbital | Frontal_Med_Orb_L |
| 14 | Gyrus rectus | Rectus_L |
| 15 | Insula | Insula_L |
| 16 | Anterior cingulate gyrus | Cingulum_Ant_L |
| 17 | Middle cingulate gyrus | Cingulum_Mid_L |
| 18 | Posterior cingulate gyrus | Cingulum_Post_L |
| 19 | Hippocampus | Hippocampus_L |
| 20 | Parahippocampal gyrus | ParaHippocampal_L |
| 21 | Amygdala | Amygdala_L |
| 22 | Calcarine fissure and surrounding cortex | Calcarine_L |
| 23 | Cuneus | Cuneus_L |
| 24 | Lingual gyrus | Lingual_L |
| 25 | Superior occipital gyrus | Occipital_Sup_L |
| 26 | Middle occipital gyrus | Occipital_Mid_L |
| 27 | Inferior occipital gyrus | Occipital_Inf_L |
| 28 | Fusiform gyrus | Fusiform_L |
| 29 | Postcentral gyrus | Postcentral_L |
| 30 | Superior parietal gyrus | Parietal_Sup_L |
| 31 | Inferior parietal gyrus | Parietal_Inf_L |
| 32 | Supramarginal gyrus | SupraMarginal_L |
| 33 | Angular gyrus | Angular_L |
| 34 | Precuneus | Precuneus_L |
| 35 | Paracentral lobule | Paracentral_Lobule_L |
| 36 | Heschl gyrus | Heschl_L |
| 37 | Superior temporal gyrus | Temporal_Sup_L |
| 38 | Temporal pole, superior temporal gyrus | Temporal_Pole_Sup_L |
| 39 | Middle temporal gyrus | Temporal_Mid_L |
| 40 | Temporal pole, middle temporal gyrus | Temporal_Pole_Mid_L |
| 41 | Inferior temporal gyrus | Temporal_Inf_L |

**Figure S1.**
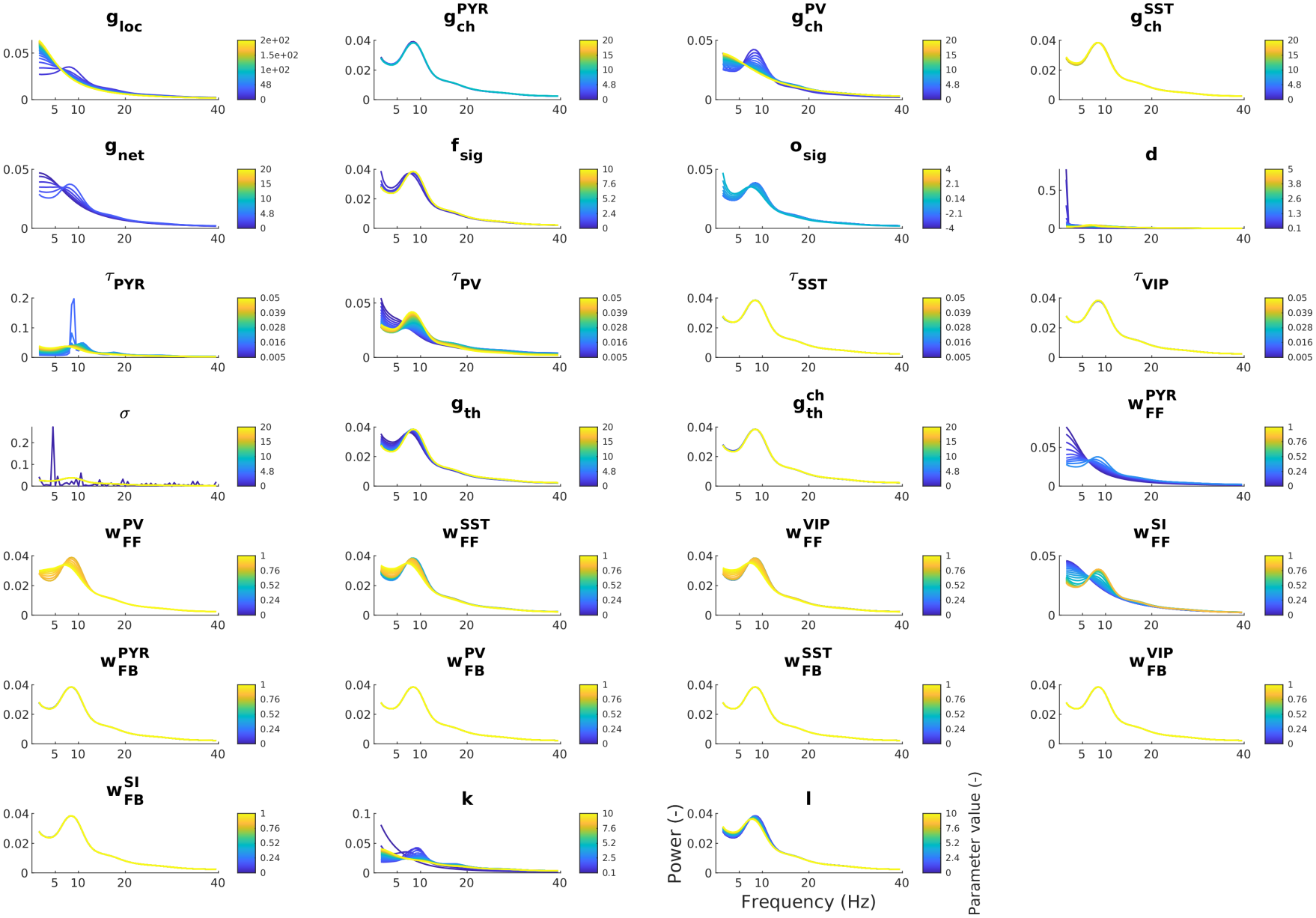
EEG power spectral changes based on one-at-a-time sensitivity analysis. Visualization of EEG power spectral density changes across frequency bands resulting from systematic parameter variations in the one-at-a-time sensitivity analysis. Each panel shows how individual model parameters influence the spectral characteristics, revealing parameter-specific effects on oscillatory dynamics across the frequency spectrum.

**Figure S2.**
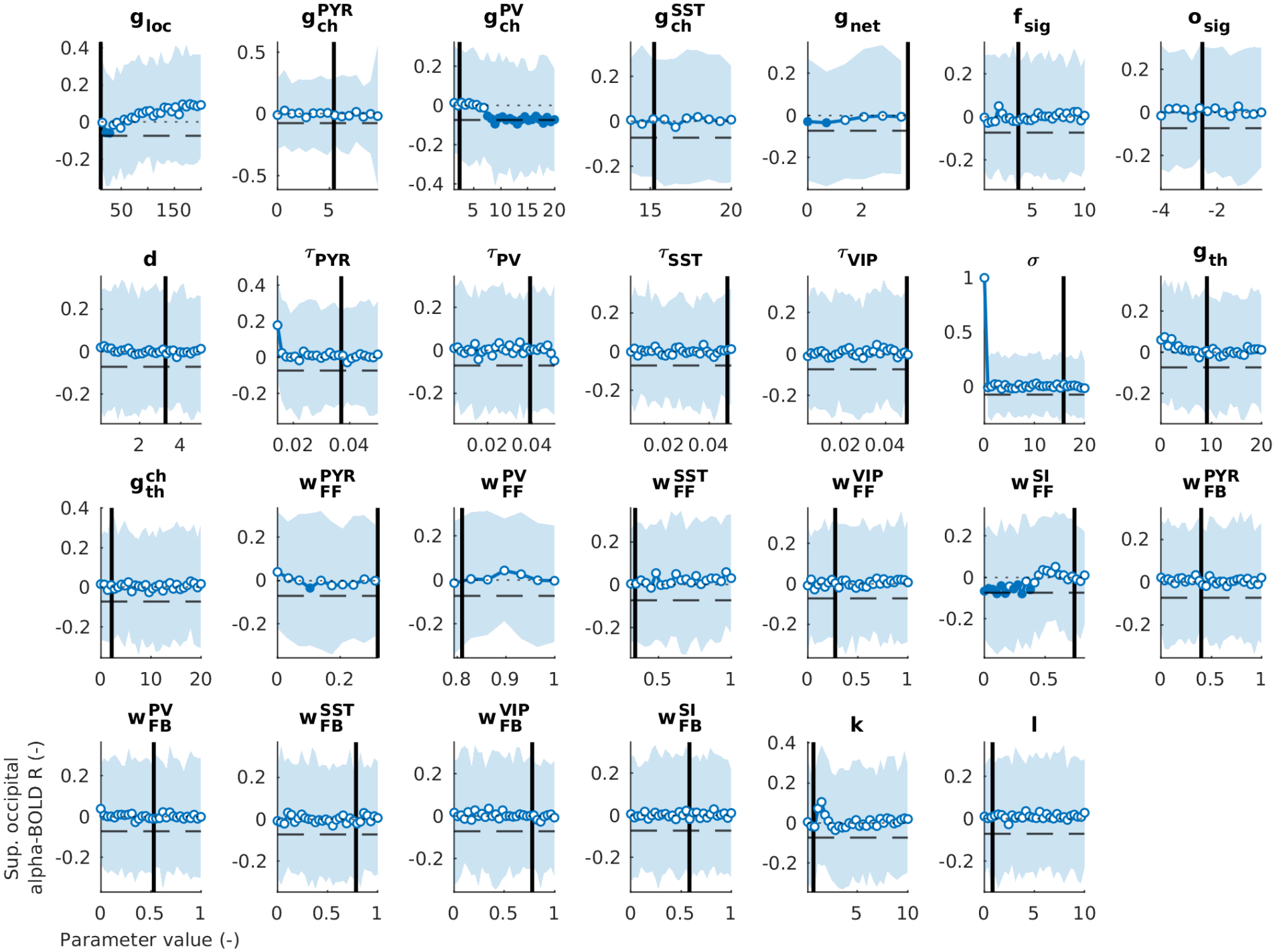
Alpha-BOLD coupling across the parameter space, all 27 parameters. For each of the 27 parameters, the correlation between the alpha-band envelope and the BOLD signal in the superior occipital gyrus, as a function of the parameter value. Each point is the median across 200 simulations, the shaded area the 5th-95th percentile range across simulations; filled points mark settings with q < 0.05 (Benjamini-Hochberg correction across the 667 analyzed settings). Vertical lines are the optimized values, dashed horizontal lines the median across the 72 subjects in the same area (−0.073). The 143 settings at which the model diverged in every simulation are not shown.

**Figure S3.**
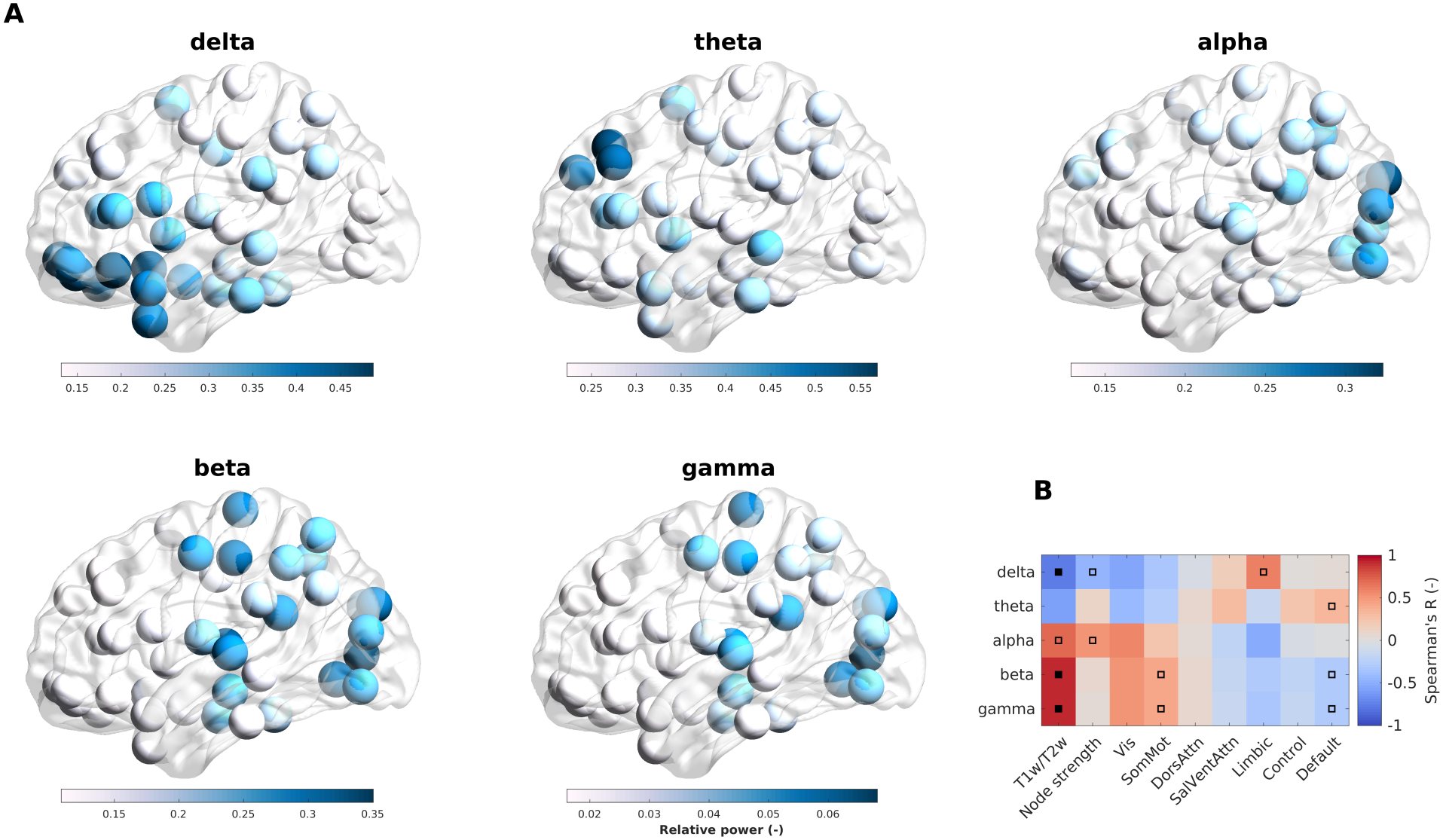
Simulated EEG band topographies. (**A**) Relative power of the simulated EEG across the brain for the canonical bands (delta, theta, alpha, beta, gamma). (**B**) Spearman correlations of band-specific relative power with T1w/T2w, structural node strength, and the seven functional networks of the Yeo atlas (Yeo et al., 2011). Filled squares indicate significance after FDR correction; empty squares indicate uncorrected significance only, assessed via BrainSMASH surrogate testing (10,000 surrogates).

**Figure S4.**
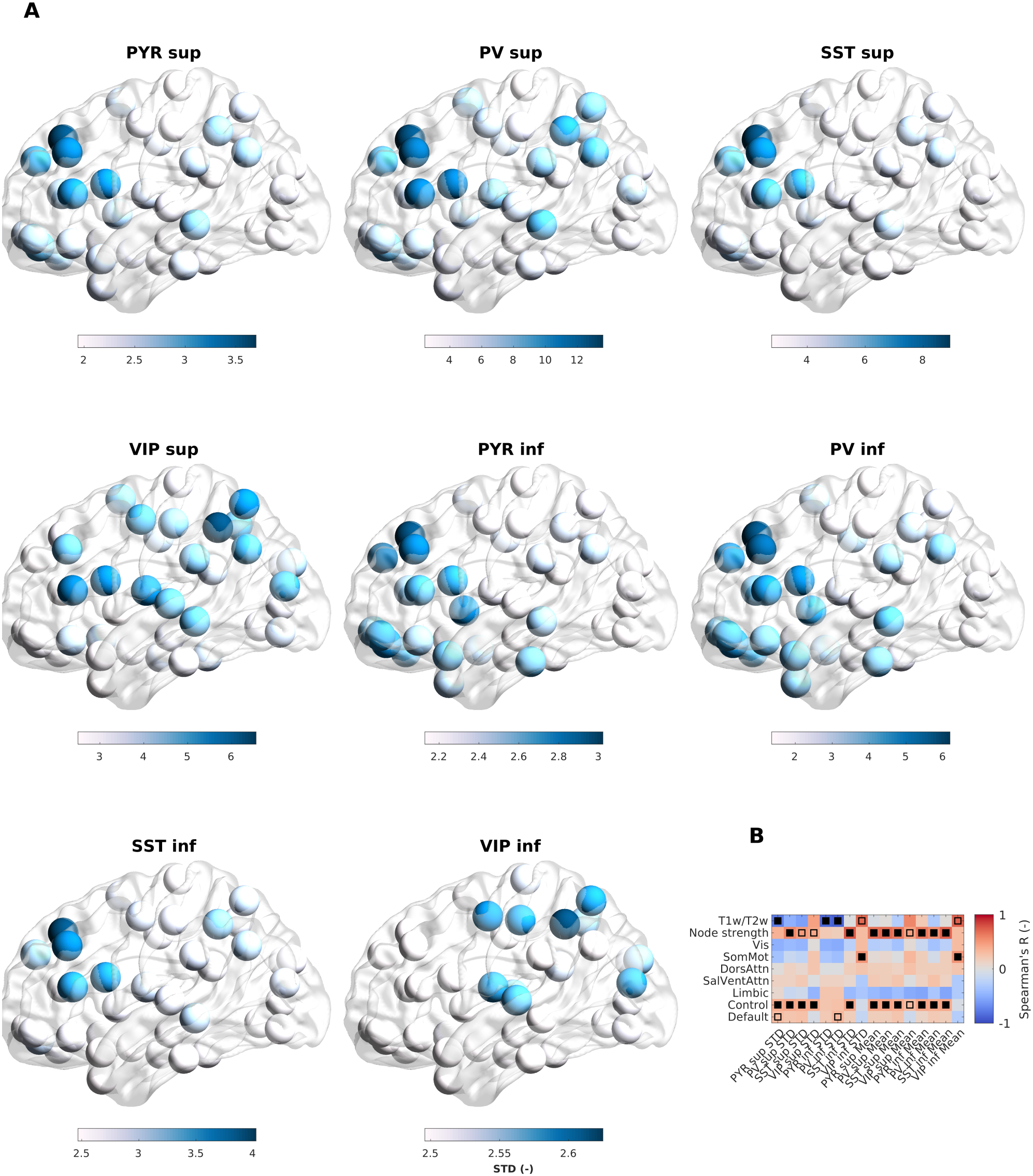
Simulated population firing rates across cortical areas. Firing rate standard deviation (STD) brain maps for different populations and correlations with cortical hierarchy, node strength, and functional networks. (**A**) Brain visualizations of firing rate STD for different neuronal populations. (**B**) Correlations of population STD and mean firing rate with T1w/T2w, node strength, and seven functional networks defined by the Yeo atlas (Yeo et al., 2011). Filled squares indicate significance after FDR correction; empty squares indicate uncorrected significance only, assessed via BrainSMASH surrogate testing (10,000 surrogates).

**Figure S5.**
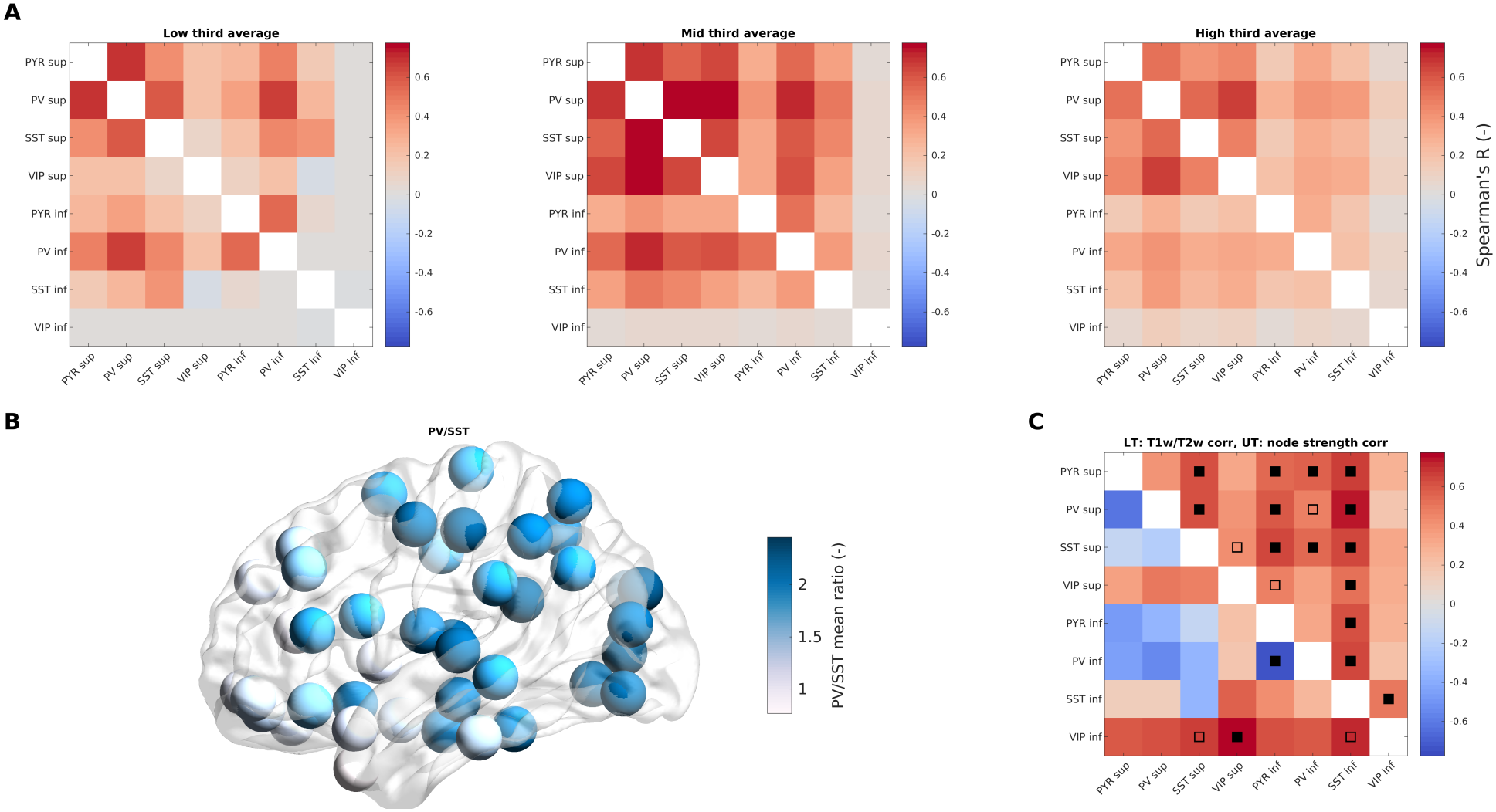
Local microcircuit coupling and PV/SST activity ratio across cortical areas. (**A**) Average local microcircuit FC matrices for cortical areas in the low, mid, and high T1w/T2w hierarchy thirds. (**B**) Brain map of PV/SST mean firing rate ratio in superficial layers, showing a hierarchical gradient correlated with T1w/T2w (*r*_s_ = 0.96 across the 41 areas, *p <* 0.001, 10,000 BrainSMASH surrogates). (**C**) Correlations of the local 8 *×* 8 microcircuit FC with T1w/T2w hierarchy (lower triangle) and with node strength (upper triangle). Filled squares indicate FDR-corrected significance; empty squares indicate uncorrected significance.

